# Quantifying Biomedical Publishing and Citation Metrics

**DOI:** 10.64898/2026.12.11.773275

**Authors:** Daniel J. Tyrrell

## Abstract

Journal citation metrics influence scientific publishing and academic evaluation, yet citation patterns are shaped by publication timing, article type, journal relationships, and geography. We analyzed public PubMed records and the NIH Open Citation Collection to develop Independent Metrics for Publication Analysis and Citation Tracking (IMPACT), an open platform including 8,631 journals, 25.6 million papers, and 550 million citations. Biomedical publishing expanded between 2005 and 2025, with growth concentrated in high-volume journals and increasing contributions from China. A monthly rolling citation rate closely tracks conventional calendar-year journal impact factor (JIF)-like calculations across journals while reducing differences attributable to publication month. Among 18,718 matched pairs with similar later citation counts, December papers received only 76% of January papers’ citations within the calendar-year counting window, but equivalent citations if a monthly rolling citation rate was used. Including reviews and other citable items increases a median journal’s citation rate by 10%, with larger effects in some journals. In some cases, a single paper contributes at least one-quarter of the citation rate in 94 journals and more than half of the citation rate in eight journals. Recurring annual reports and guidelines account for much of this concentration. Geographic preferences in citation practices are found to be widespread. In 33 of 35 journals in different regions, there were a disproportionate share of citations from the home region. These findings demonstrate that journal citation rates reflect publishing practices and citation communities and may be a poor reflection of research quality of individual papers. Open, monthly metrics democratize publication and citation practices in biomedical science for transparent evaluation.

## INTRODUCTION

Journal citation metrics partially determine where scientists publish, how they are hired and promoted, and which journals libraries subscribe to. The most widely used metric is the Journal Impact Factor (JIF) which is a proprietary yearly ratio of citations to a journal’s recent papers published annually in June by Clarivate in the Journal Citation Reports (JCR). The value of the JIF depends on behaviors by authors, editors, and publishers that may not represent the quality of individual papers; however, these decisions are difficult to measure because the underlying data are limited and potentially flawed.

Here, we used public PubMed records and the NIH Open Citation Collection to build Independent Metrics for Publication Analysis and Citation Tracking (IMPACT), an open, monthly 24-month citation rate for all 8,631 PubMed-indexed journals. With this, we demonstrate how biomedical publishing has changed over two decades and how publication practices, reviews, recurring reports, linked journals, and publishing locations affect journal publication practices and citation rates.

## RESULTS

### Biomedical publishing has shifted toward high-volume journals

Over the past two decades, there has been a shift in where biomedical papers are published from. PubMed is a free database from the US National Library of Medicine that indexes about 40 million papers in biomedical journals and records each paper’s journal, publication date, authors, affiliations, and article type. We plotted research institutions by their share of all PubMed citable items and their share of the papers in five flagship journals in both basic and clinical science: Nature, Science, Cell, NEJM and Lancet (Fig. 1, A and B; see materials and methods). In 2001-05, first authors in the USA wrote 33% of all citable items and 55% of flagship papers whereas first authors in China wrote 4.0% of all items and 1.1% of flagship papers. By 2021-25, the USA’s shares were 19% and 49%, and China’s increased to 24% and 10%, respectively. Most institutions in the USA and Europe are above the line of equal shares, indicating they publish a larger share in flagship journals. Harvard held 6.1% of flagship papers in 2021-25 but 0.7% of all papers; however, the Chinese Academy of Sciences moved above the line, from 0.3% in 2001-05 to 1.4% in 2021-25 of flagship papers (Fig. 1, A and B).

**Fig. 1.**
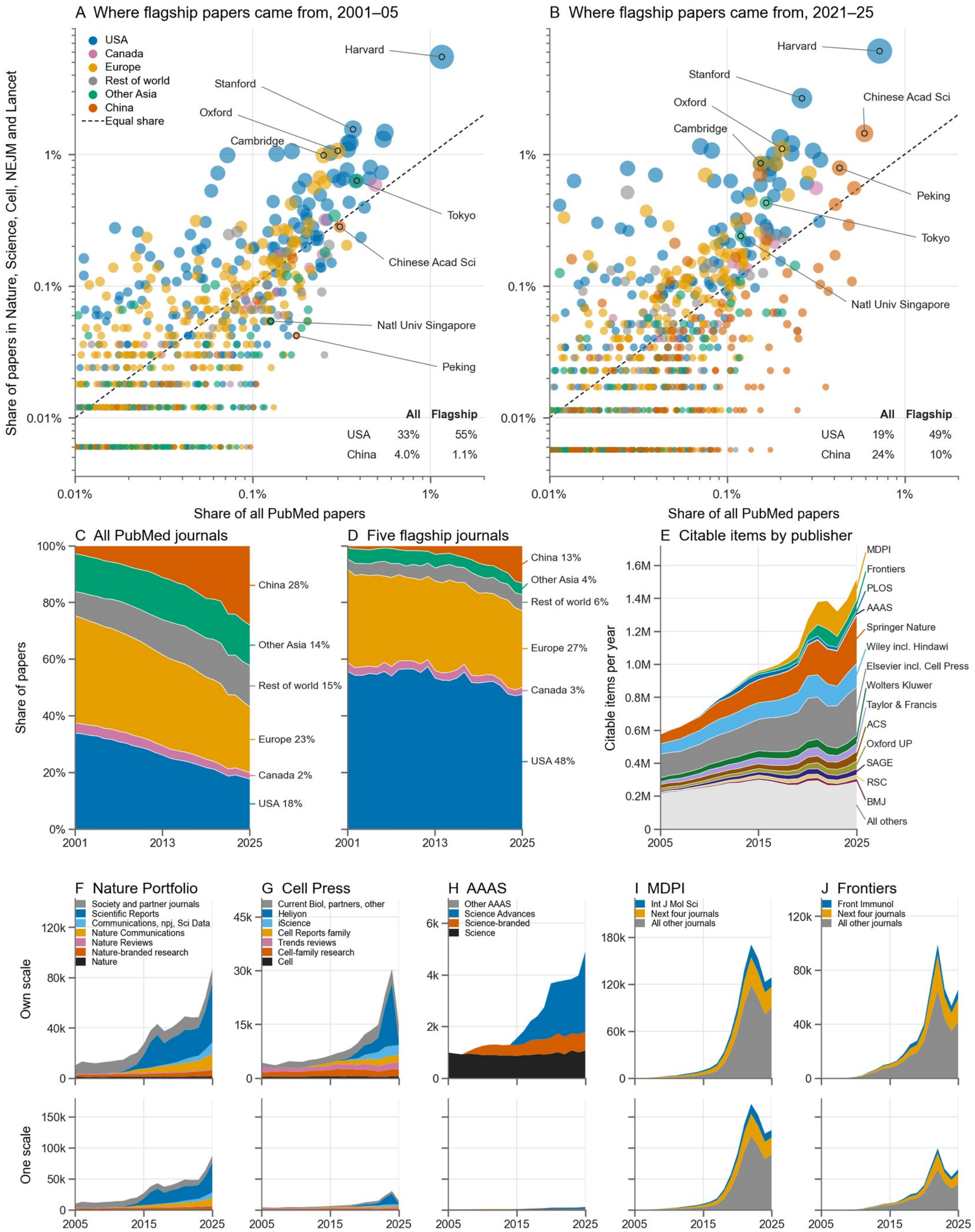
In two decades, biomedical publishing has shifted toward China and toward high-volume journals, while flagship journals have changed more slowly. (A and B) Institutions with at least 0.01% of PubMed citable items in 2001-05 (A) and 2021-25 (B): share of all citable items (across) against share in the flagships Nature, Science, Cell, NEJM and Lancet (up); dot size, flagship papers. Each paper counts for its first author’s first-named institution. Named, the two institutions with most flagship papers in 2021-25 in the USA, Europe, China and Other Asia. Tables, each country’s share of all and flagship papers. (C and D) Each region’s share of citable items per year by first author’s country, in all PubMed journals (C) and the five flagships (D). (E) Citable items per year by publisher, from the DOI prefix, grouped by current owner. All others are smaller prefixes (fig. S2C) and papers with no clear publisher. (F to J) Citable items per year at five publishers by journal group, on each publisher’s own scale (upper) and one shared scale (lower). Black, flagship; orange, journals carrying its name; pink, review journals; yellow, next tier; light blue, newer broad journals; blue, largest high-volume journal; gray, others.

The yearly shares show the same change (Fig. 1, C and D). In 2025, China supplied 28% of first-author publications in PubMed journals while the USA supplied 18% and Europe supplied 23% (Fig. 1C). In the flagship journals, China supplied 13% and the USA 48% in 2025. This change continues the rise of Chinese publishing in biomedical science that others have reported (*1*). PubMed only reliably records all affiliations from about 2014 onward. We used recent years, 2021-25, to examine region-specific publication distributions (fig. S1). Institutions in China appeared on 22% of institution listings in all journals but only between 3% and 16% of the papers in each flagship journal compared with North America where institutions appeared on 26% of all papers but between 30% and 57% of papers in the flagship journals (fig. S1A). Fewer institutions are represented in the flagship journals. The 10 institutions with the most publications in flagship journals account for 13% and 19% of the papers compared to only 6% in a random sample of the same size for all journals (fig. S1B). Of large institutions, 43% and 71% had at least one paper in each flagship, but only about 2% appeared in a flagship journal more than five times as often as in PubMed as a whole (fig. S1C).

Publishing has also grown from 2005-2025. PubMed indexed journals published 577,768 citable items in 2005 and 1,524,089 in 2025 (Fig. 1E). Each paper in PubMed is assigned to a publisher DOI, and in 2025, Springer Nature and Elsevier each held 19% of items which are the largest single publishers (Fig. 1E). Since the wide adoption of the internet, open-access online-only journals have expanded widely, and the largest of these now publish tens of thousands of papers a year (fig. S2A). Scientific Reports, a journal in the Nature Publishing Group, published 47,454 citable items in 2025, Cureus, a Springer Nature publication, published 25,098 in 2024, and PLoS One, a Public Library of Science journal, published 31,518 at its peak in 2013 (fig. S2A). In 2015, MDPI journals published only 1% of PubMed citable items; however, this expanded to 12% in 2022 and 8% in 2025 (fig. S2B). Similarly, Frontiers published only 1% of all PubMed papers in 2015, 7% in 2022, and 4% in 2025 (fig. S2B). There are many other smaller publishers but none accounted for more than 0.6% of items in 2021-25 (fig. S2C).

The older publishing groups such as Nature Portfolio, Cell Press (acquired by Elsevier in 1999), and AAAS all grew from 2005-25 through addition of broad journals that they added alongside their flagship titles (Fig. 1, F to H). Nature Portfolio published 10,150 citable items in 2005 and 86,912 in 2025. The flagship, Nature published 1,119 citable items in 2005 and 1,335 in 2025. The increased output is primarily due to open-access alternatives. In 2025, 47,454 publications (55% of all Nature Portfolio papers) were in Scientific Reports and 12,154 (14%) were in Nature Communications (Fig. 1F). This is similar at both Cell Press and AAAS but to different degrees. Cell Press’s Heliyon grew to 17,370 items in 2024, 57% of Cell Press’s items that year, and fell to 1,143 in 2025 (Fig. 1G). Science Advances published 3,110 items (63% of AAAS’s items) and Science 1,066 (22%) in 2025 (Fig. 1H). MDPI and Frontiers, the two largest publishers that publish only open-access journals, have no flagship title. However, Int J Mol Sci published 181 PubMed citable items in 2008 (16% of MDPI’s items) but exploded to 16,920 at its peak in 2023, a 93-fold increase from 2008, and 11,965 (9%) in 2025 (Fig. 1I). MDPI published 152,679 articles in 2023, exceeding Nature Portfolio, Cell Press, and AAAS combined, at 75,651 in that year. Frontiers’ largest journal, Front Immunol held only 70 items in 2011 (3% of Frontiers’ items) and similarly increased to 6,549 (10%) in 2025 (Fig. 1J). Other publishers show the same rise and, in some cases, a fall (fig. S2, D to F). The largest PLOS journal, PLoS One, peaked at 31,517 items in 2013. Hindawi grew to 21,604 items in 2022 and fell to 6,034 in 2025, after a string of mass retractions. Cureus, a Springer Nature publication, grew from 205 items in 2015 to 25,098 in 2024. Hanson and colleagues call this growth a strain on scientific publishing, because the growth in the number of papers has outpaced the number of scientists who write, review and edit them (*2*). These changes affect journal metrics like citation rates such as the JIF which have downstream impacts on the scientific industry as a whole.

### Publication month skews JIFs but not rolling rates

The JIF of a journal is a ratio where the numerator is the number of citations made in a year to items the journal published in the two previous years, and the denominator is the number of citable items the journal published in those two years. A JIF of 5.0 means that the journal’s recent items received five citations each, on average, in that year. Citation metrics for science were first proposed in 1955 by Eugene Garfield who founded the Institute for Scientific Information (ISI) in 1956 for that purpose (*3*). The ISI first sold the Journal Citation Reports (JCR), which publish the JIF, in 1975 (*4*, *5*). Thomson acquired the ISI in 1992 and became part of Thomson Reuters in 2008. In 2016, Thomson Reuters sold the business to private equity, which renamed it Clarivate. The JCR has been a commercial product for its entire existence.

Garfield designed the JIF to help librarians and publishers choose journals to subscribe to (*4*, *5*). Now, academic institutions use JIFs as a proxy for journal prestige when evaluating faculty for hiring, promotion and tenure. Some departments set publication requirements above specific JIF thresholds, which treats the metric as a measure of research quality. Grant review panels use it similarly, explicitly or implicitly. In 2016, 40% of research-intensive universities in the USA and Canada mentioned the JIF in their review, promotion, and tenure documents (*6*). Researchers may target journals by their JIF for publishing their work in order to advance their careers. Many in academia now use the JIF as a proxy for research quality.

Despite potential merits, the JIF has both conceptual and technical flaws. Critics, and Garfield himself, warned against the use of a journal average to judge single papers (*5*, *7*, *8*). The San Francisco Declaration on Research Assessment and the Leiden Manifesto ask evaluators to stop this use (*9*, *10*). It has been reported that a small number of papers receive most of a journal’s citations (*7*), and citation rates differ greatly by field and by the size of a field. Furthermore, journals may publish many different types of papers which may be cited more or less depending on type. Reviews receive more citations than research articles (*11*), and journals can inflate their JIF through selected publishing of review articles or coercive citation practices (*12*, *13*). Finally, the list of journal JIFs, in the JCR, is behind a paywall which places a barrier to access the data (*14*).

Public data now make an open alternative possible. The NIH Open Citation Collection provides every citation link between papers indexed in PubMed (*15*). With PubMed records, anyone can compute a citation rate. We used these data to build IMPACT, a free monthly citation rate for every journal indexed in PubMed. It covers 8,631 journals, 25.6 million papers from 2003 to 2026, and 550 million citations (see materials and methods).

The JIF is currently calculated in calendar years. The 2024 JIF counts citations made in 2024 to items published in 2022 and 2023. A paper published in November 2005, such as Hirsch’s paper on the h-index in PNAS (*16*), counts in the 2006 and 2007 JIFs. It received 10 citations in 2006 and 24 in 2007, which is 1.2% of its 2,839 citations through 2025 (fig. S3A). Hanahan and Weinberg’s 2011 review, *Hallmarks of Cancer*, appeared in Cell in March (*17*). Its two JIF years hold 7.8% of its 48,251 citations (fig. S3B). These 2 papers highlight a quirk about the JIF calculation. Whether a paper is published in November or March, their citations starting in the following January begin to count toward the journal’s JIF. The November paper only had 1 month to begin accumulating citations whereas the March paper had 9 months. This matters because citations to a new paper build for about two years after publication (Fig. 2A). A paper published in January thus has 11 months to gather citations before its first counted year, and a paper published in December has none.

**Fig. 2.**
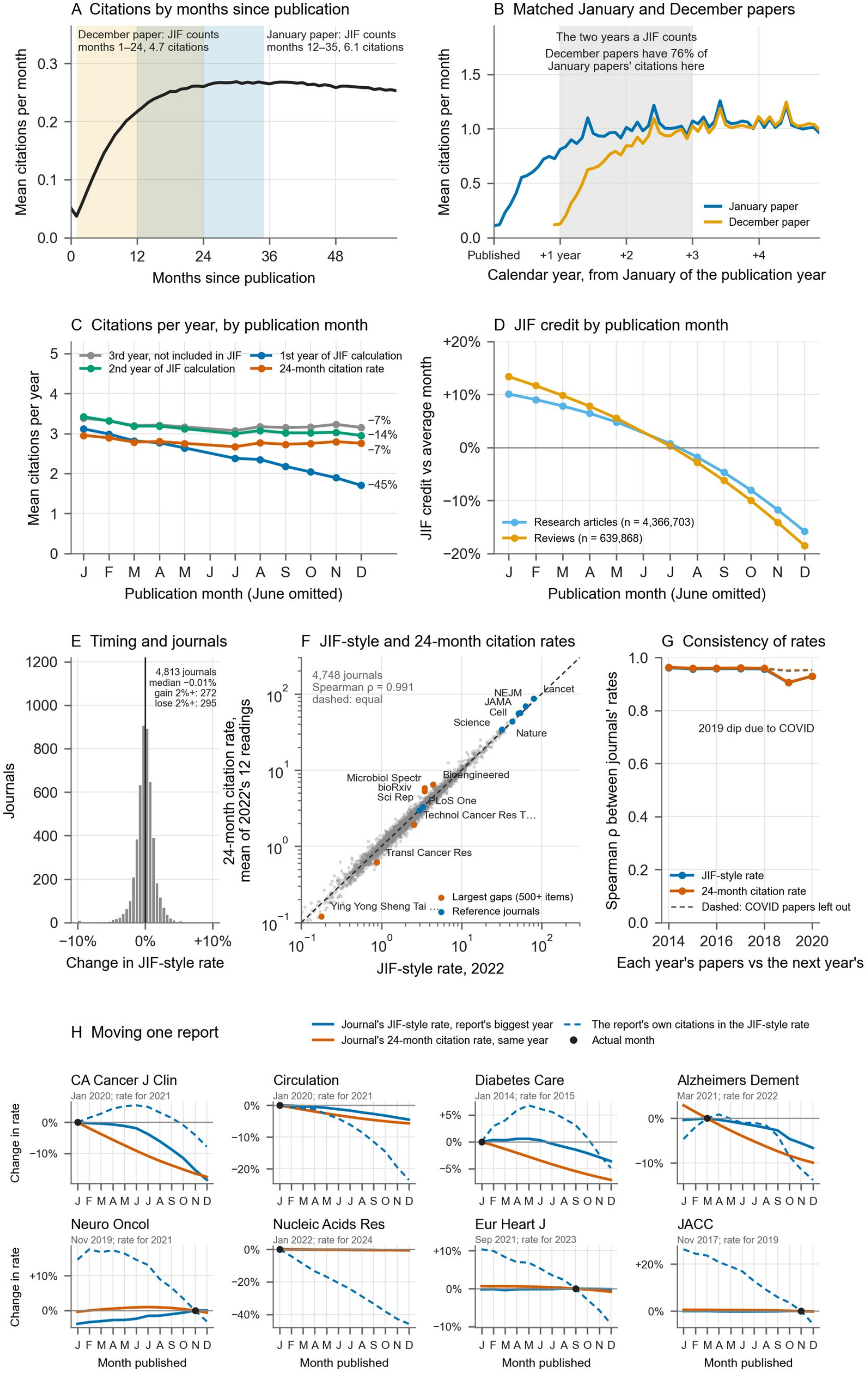
Publication month changes how much of a paper’s citations a JIF-style rate counts, while journals gain little overall and the 24-month citation rate ranks them the same way. **(A)** Mean monthly citations by age, for 4,366,703 research articles from 2014-19. Shading, the months a calendar-year JIF counts for December (yellow) and January (blue) papers. **(B)** The same for 18,718 matched January and December papers, by month since the start of the publication year; gray, the years a JIF counts. **(C)** Mean citations in the first three calendar years after publication, and per year in the 24-month citation rate, by publication month. **(D)** Citations a JIF would count for one paper published in each month, relative to the average month. **(E)** Change in JIF-counted citations from the months of each journal’s papers, against shuffled months (4,813 journals). **(F)** JIF-style rate for 2022 against the mean of its twelve 24-month citation rates (4,748 journals; Spearman ρ = 0.991). Orange, largest differences; blue, reference journals. **(G)** Correlation of journals’ rates between consecutive years’ papers; dashed, without COVID-19 papers. **(H)** Change in rates when the top report of each of eight annual series (fig. S4E) moves within its year. Dot, actual month.

Since freely available PubMed records of publications and citations have been reliable on a monthly basis since at least the late 1990s, we instead computed a 24-month rolling citation rate for each month. For example, the rate for April 2025 takes every citable item a journal published from May 2022 to April 2024. It counts the citations those items received from May 2024 to April 2025 and divides by the number of those items. A paper published in May 2022 enters the rate 12 months later, in May 2023, and stays in it for 24 months, through April 2025. In each of those months, the paper adds its citations from the previous 12 months to the numerator and counts as 1 in the denominator. The December reading of this rate equals a JIF computed from the same data, which we call the JIF-style rate since we did not purchase Clarivate’s official JCR. We used PubMed categories and counted citable items as research articles, reviews, case reports, and guidelines (see materials and methods). Citations made by errata, retraction notices and expressions of concern do not count toward the 24-month rolling citation rate calculation.

The difference between the JIF-style rate and the 24-month rolling citation rate is the months that contribute. To measure the effect of the publication month, we matched 18,718 pairs of January and December papers from the same journals, year, and article type (see materials and methods). The papers in each pair had similar citations three to six years after publication (Fig. 2B). In the two years a JIF-style rate counts, the December papers received 76% of the citations of the January papers. In each paper’s own first 24 months, they received 100%. Across 4.4 million research articles, papers published in December received 45% fewer citations than similar papers published in January in the first JIF year and 14% fewer in the second (Fig. 2C). By using a rolling 24-month citation rate, all papers citations are counted in the 24 months after publication, and these received 7% fewer citations if published in December compared to January in both years following publication (Fig. 2C). At the same age, papers published in December had 93% of the citations of papers published in January after five years (fig. S3C). Both rates predict later citations about equally well. Their correlations with citations in years 4 to 6 were 0.776 for the JIF-style rate and 0.793 for the 24-month rate for single papers, and 0.954 and 0.956 for journals (fig. S3D).

A JIF-style citation rate count would increase by +10% if an average paper moved from being published in an average month to being published in January (Fig. 2D). It would count for -16% if the paper moved to December. For reviews, the values are more pronounced at +13% and -19%, respectively. Across all journals, reviews and other items are spread evenly over the year: in each year from 2005 to 2024, about 27% of each appeared from January to March which suggests there are not widespread efforts to publish earlier in the year to inflate JIF-style citation rates (fig. S3E).

Despite the lack of evidence of widespread changes in publication practices, the potential to increase JIF-style citation rates by publishing early in the year exists. We re-assigned the publication months of articles published in 4,813 journals randomly within the same publication years; however, the median journal changed by only -0.01% (Fig. 2E). Of 4,813 journals, 272 gained 2% or more and 295 lost 2% or more. The largest gains were about 4%, and the largest losses 9% for J Med Virol and 5.5% for Lancet (fig. S4A). These reflect journals that are outliers and either gain or suffer from the months in which papers are published. Some journals publish reviews earlier in the year compared with other items, and some later (fig. S4B). In J Nanosci Nanotechnol, about 75% of reviews appeared from January to March compared with 30% of its other items. If every paper moved 6 or 9 months later, most journals’ counted citations changed by a few percent while others, like Lancet had larger changes (fig. S4C).

A benefit of using a rolling monthly rate is that it largely tracks the information scientists rely on that the JIF-style rate provides. The mean of a journal’s 12 monthly readings in 2022 using a rolling rate correlates strongly with the JIF-style rate at ρ = 0.991 across 4,748 journals (Fig. 2F). The two rates rank journals consistently from year to year, near 0.96, with a dip for 2019 papers which is explained by COVID-19 papers (Fig. 2G). Two major benefits of the 24-month rolling rate that we provide are that it can be calculated monthly rather than yearly and is freely available.

We found that highly cited papers can exert the greatest influence in the citation rate of a journal by altering the month in which they are published. We moved the most-cited annual report of each of eight annual series to each month of its year (Fig. 2H). By shifting the publication month to December, a report’s own citations fell between 3.1% and 45.8%. CA Cancer J Clin has historically published its *Cancer Statistics* report in January; however, if this report was published in December instead, its JIF-style rate for 2021 would have fallen by 18.5%. A single late-year paper moved to January could increase its own counted citations between 14% and 220%, and its journal’s JIF-style rate by up to 7.4% (fig. S4D). Five of the eight series in Fig. 2H publish between January and March, and most of these series publish their largest reports early in the year (fig. S4E). Since these annual reports are published yearly and reliably have high citation rates, publication within the first few months of the year increases the journal’s JIF-style citation rate but has little effect on a rolling citation rate.

### Reviews increase citation rates and flagship journals outrank siblings

Because reviews receive more citations than research articles, a journal can raise its rate by publishing more reviews (*11*). To measure this effect in PubMed-indexed journals, we compared each journal’s rate for all citable items with its rate for research articles alone (see materials and methods). In November 2025, the inclusion of all citable items raised the median journal’s rate by 10% (2,533 journals, Fig. 3A). The change was +29% for Cell and +30% for JAMA, but only +2% to +5% for Nature, Science, and Scientific Reports. Signal Transduct Target Ther had the largest positive change, +343%, and its rate for research articles was 17.1, and its rate for all citable items was 75.7. NEJM’s rate fell by 30%, because its other citable items receive fewer citations than its research articles which often include highly-cited clinical trials results.

**Fig. 3.**
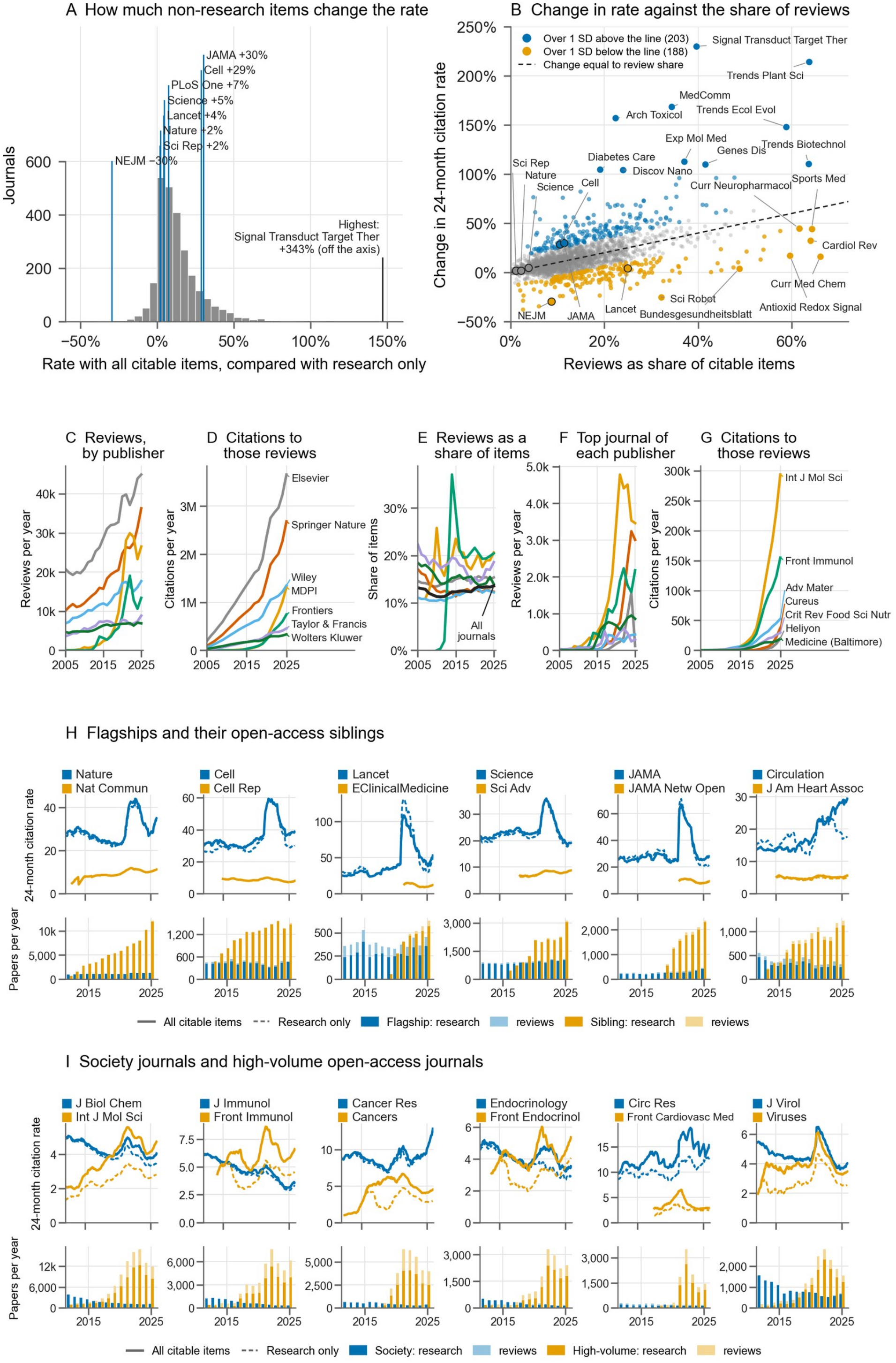
Non-research items raise most journals’ rates, and flagships keep far higher rates than their open-access siblings. **(A)** Change in the 24-month citation rate at November 2025 when all citable items are counted rather than research articles only, for 2,533 journals; median +10%. Reference journals are marked. **(B)** The change in A against the review share of citable items. Dashed line, change equal to review share; blue and orange, journals more than 1 SD above or below it. fig. S5 shows the six journals furthest from the fit. **(C)** Reviews per year for the seven publishers with the most reviews in 2023-25, grouped by owner as in Fig. 1E. **(D)** Yearly citations to those publishers’ reviews. **(E)** Reviews as a share of citable items. Black, all journals. **(F)** Reviews per year in each publisher’s journal with the most reviews in 2023-25. **(G)** Yearly citations to the reviews in F. **(H)** Six flagships and their open-access siblings: 24-month citation rates for all citable items (solid) and research only (dashed), above research papers (dark) and reviews (light) per year. **(I)** The same for six pairs of a society journal and a high-volume journal in the same field (table S1).

The change in rate correlates with the share of reviews (Fig. 3B). A straight-line fit has a near perfect correlation with slope of 1.06 and an intercept near zero. On this line, a journal’s reviews receive about twice as many citations per item as its research articles. Journals far above the line, such as Trends Plant Sci and Arch Toxicol, publish reviews that receive many times the citations of their research articles (fig. S5).

Reviews also grew at the level of publishers. In 2025, Elsevier published 44,907 reviews and Springer Nature 36,282 (Fig. 3C). MDPI published 26,518 reviews and Frontiers 13,409, after few reviews before 2015. In 2025, Elsevier’s reviews received 3.7 million citations and Springer Nature’s 2.7 million (Fig. 3D). At both MDPI and Frontiers, reviews were 20% of citable items in 2025, compared to 13% across all journals (Fig. 3E). For five of the seven publishers, the largest source of reviews is now a high-volume, online-only, open-access journal (Fig. 3F). Int J Mol Sci published up to 4,784 reviews in one year, Front Immunol up to 2,232, and Cureus up to 3,240. In 2025, the reviews in Int J Mol Sci received 294,000 citations and those in Front Immunol 155,000 (Fig. 3G).

Many publishers operate a selective flagship journal and one or more broad open-access journals. We compared six of these pairs (Fig. 3H). In November 2025, each flagship had a rate 2.2 to 5.2 times the rate of its sibling open-access journal. Nature had a rate of 35.0 and Nature Communications 11.2. Cell had 38.8 and Cell Reports 8.0. Lancet had 52.8 and EClinicalMedicine 12.0. The sibling journals emerged since 2010 and now publish more research papers than their flagship counterparts with Nat Commun as the most striking, having published 11,968 research articles in 2025. The flagship journals appear in print in contrast to the online-only sibling journals. This arrangement allows the flagship journals to be selective. If the flagship journal rejects a paper a sibling journal from the same publisher can accept it. Nearly every large publisher has added such journals (Fig. 1, F to J).

In addition to high-volume, open-access sibling journals from historical publishing groups, high-volume open-access journals from newer publishers such as MDPI and Frontiers now also compete with older society journals in the same field (Fig. 3I). We examined six pairs of society journals and their open-access high-volume competitors. In three of the six pairs, the newer open-access-only journal had the higher 24-month rolling citation rate in November 2025. The more striking difference is the volume published by each pair. Front Immunol, which began in 2010, published 6,549 citable items in 2025 and 2,178 of them were reviews compared with J Immunol, which began in 1916, and published 346 articles with 29 reviews in 2025. This trend in high volume open-access-only publication was true for J Biol Chem compared with Int J Mol Sci, Cancer Res and Cancers, Endocrinology and Front Endocrinol, Circ Res and Front Cardiovasc Med, and J Virol and Viruses.

### Recurring annual reports and guidelines boost some citation rates

Citation rates to papers in many journals have been reported to be highly skewed (*7*, *14*). One paper can boost a journal’s citation rate far beyond what an average paper contributes. For each journal, we measured the share of its December 2024 24-month rolling citation rate that derived from its most-cited paper (Fig. 4A). For the median journal, the most-cited paper contributed 4.7% to the citation rate. In 94 journals, one paper accounted for at least 25% of the citation rate, and in 8 journals one paper accounted for more than 50% of the journal’s citation rate.

**Fig. 4.**
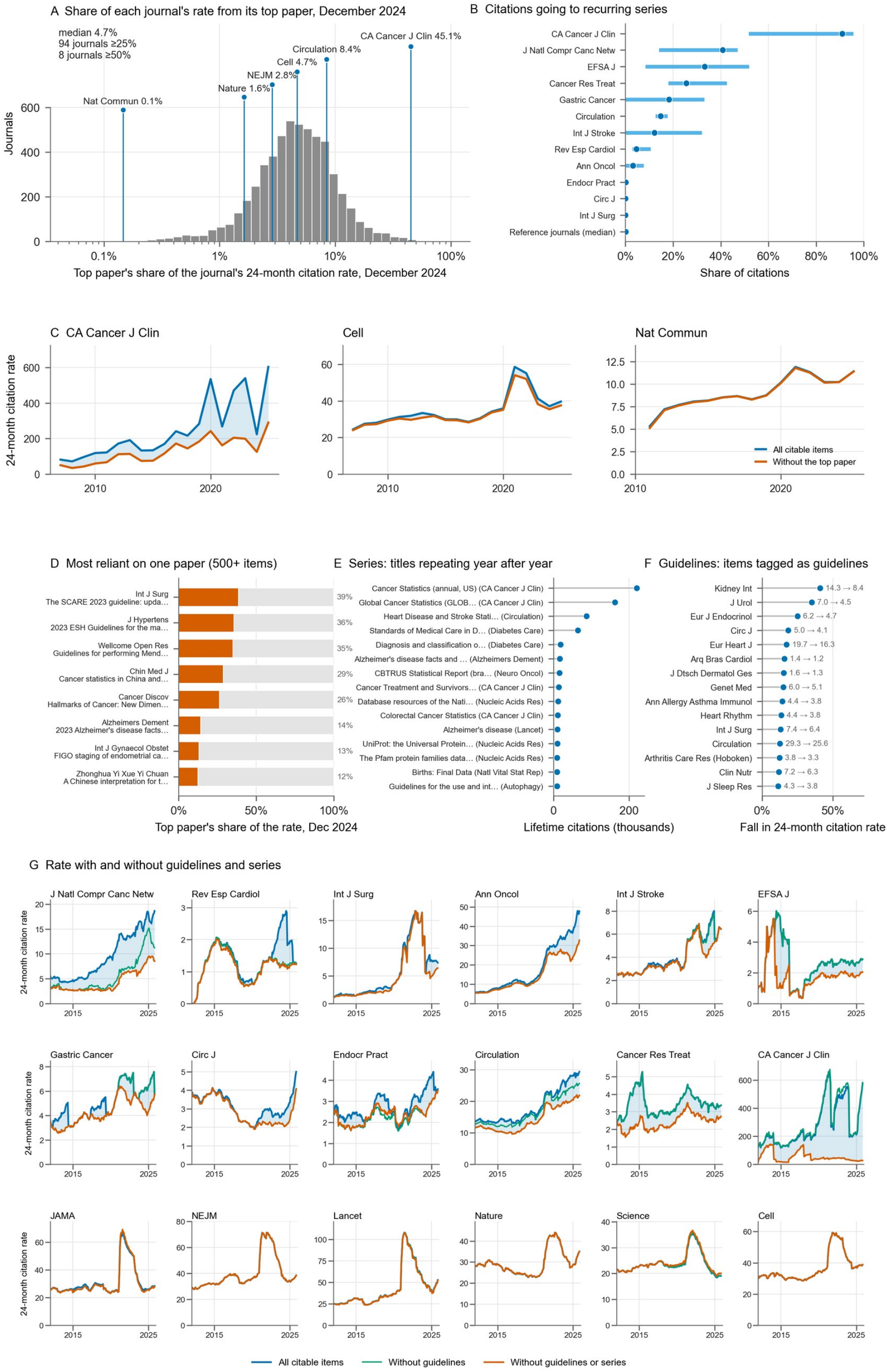
A few papers, and the recurring reports and guidelines among them, hold up some journals’ rates. **(A)** Share of each journal’s 24-month citation rate at December 2024 that comes from its most-cited paper, for 5,528 journals. Log scale. **(B)** Share of each journal’s December rate going to recurring series, for the journals in G. Dots, mean for 2021-25; bars, range from 2015 to 2025; bottom row, median of the eight reference journals. **(C)** 24-month citation rate at each December with and without that year’s top paper, for CA Cancer J Clin (high), Cell (median) and Nat Commun (low). **(D)** The eight journals with at least 500 citable items most reliant on one paper at December 2024, with the start of its title. Orange, the paper’s share of the rate. **(E)** The 15 most-cited recurring series, by lifetime citations. **(F)** The 15 journals whose rate at November 2025 falls most when guidelines are removed, among 1,847 journals. Numbers, the rate before and after. **(G)** 24-month citation rate with all citable items, without guidelines, and without guidelines or series, for the 11 journals with the largest fall, CA Cancer J Clin and six reference journals.

Many of these papers are recurring global or regional statistics and guidelines articles. We defined a series as a title that repeats in at least three different years in one journal (see materials and methods). From 2021 to 2025, series supplied a between 19% and 91% of the rate of 4 leading cancer journals, CA Cancer J Clin, J Natl Compr Canc Netw, Cancer Res Treat, and Gastric Cancer (Fig. 4B). For the median reference journal, the share was small. Without its most-cited paper, the 2020 rate of CA Cancer J Clin falls from 534 to 242 (Fig. 4C). The rates of Cell, a journal at the median, and Nat Commun, where the top paper supplied only 0.1% of the rate, change little. The papers that drive the citation rate dramatically are mostly guidelines, statistics reports and consensus statements (Fig. 4D). These have an outsized impact when they are both highly cited and published in journals with few total citable items. CA Cancer J Clin published only 33 citable items in 2020. Among journals with at least 500 citable items, the SCARE 2023 guideline supplied 39% of the citation rate of Int J Surg. The 2023 European Society of Hypertension guidelines supplied 36% of the rate of J Hypertens. Hallmarks of Cancer: New Dimensions supplied 26% of the rate of Cancer Discov. This paper continues a series of reviews that began in Cell (*17*, *18*). The 2011 paper in that series received more than 48,000 citations from PubMed papers through 2025 (fig. S3B).

We found 3,515 series, which hold 24,478 papers (Fig. 4E). The annual Cancer Statistics report in CA Cancer J Clin received 219,750 citations in its lifetime, and GLOBOCAN received 162,122 (*19*). Only 2.4% of guidelines belong to a series. Even guidelines that do not recur have a similar outsized effect on the citation rates for the years they are included. Without the items that PubMed tags as guidelines, the citation rate of Kidney Int would fall from 14.3 to 8.4 (Fig. 4F). Without guidelines and series, the rates of several journals would decrease by half or more while the rates of the median reference journals would experience almost no change (Fig. 4G).

### Some linked journals drive specific citation rates

Recurring reports receive citations from a wide variety of other journals. We asked which journals depend both on one paper and on one citing journal (Fig. 5A). Of 2,457 journals, Int J Surg was the only journal high for both measures. In 2024, 33% of its citations came from one outside journal, and 39% went to a single paper. Int J Surg publishes the SCARE, PROCESS, and STROCSS reporting guidelines annually (*20*). The citation rate for Int J Surg peaked at 16.7 in November 2022; however, without the 15 guideline papers, that rate would have been 10.0, and without citations from Int J Surg Case Rep and Ann Med Surg, it would also have dropped from 16.7 to 10.1 (Fig. 5B). Int J Surg Case Rep and Ann Med Surg accounted for 91% of all citations to SCARE, 49% of all citations to PROCESS, and 35% of the citations to STROCSS (Fig. 5C). For each of the ten most-cited series, the three largest citing journals together supplied less than 15% of its citations, so Int J Surg stands out as an outlier.

**Fig. 5.**
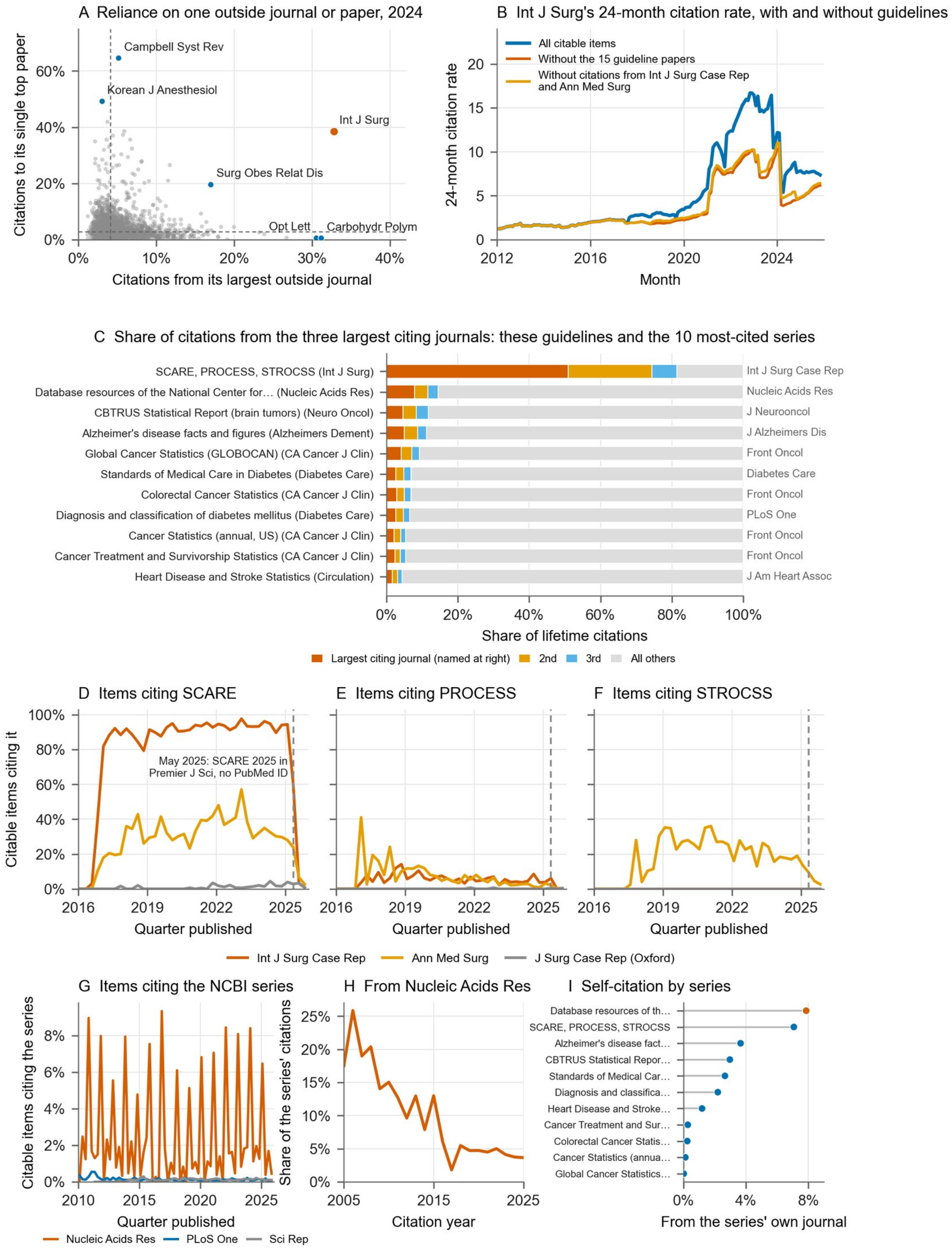
Citations to Int J Surg’s reporting guidelines come largely from two linked journals, unlike other recurring series. **(A)** Share of 2024 citations from the largest outside citing journal against share going to the top paper, for 2,457 journals; dashed lines, medians. Int J Surg alone is high on both. **(B)** Int J Surg’s 24-month citation rate with all citable items, without its 15 SCARE, PROCESS and STROCSS papers, and without citations from Int J Surg Case Rep and Ann Med Surg. **(C)** Share of lifetime citations from the three largest citing journals, for these guidelines and the 10 most-cited series (Fig. 4E). The largest is named at right. **(D to F)** Share of citable items citing each guideline, by quarter. J Surg Case Rep, from another publisher, is the comparison. Dashed line, May 2025, when SCARE 2025 appeared outside PubMed. **(G)** The same for the NCBI "Database resources" series in Nucleic Acids Res and its next two largest citing journals. Tall spikes are the annual database issue. **(H)** Share of the series’ citations each year from Nucleic Acids Res. **(I)** Share of lifetime citations from each series’ own journal. Orange, the NCBI series.

From 2018 to early 2025, a median 93% of the citable items in Int J Surg Case Rep cited SCARE, and 33% of the items in Ann Med Surg cited SCARE (Fig. 5D). J Surg Case Rep is a case report journal from a different publisher and only ∼1% of papers cited SCARE (Fig. 5D). About 5% of the items in Int J Surg Case Rep and Ann Med Surg cited PROCESS (Fig. 5E). About 24% of the items in Ann Med Surg cited STROCSS, and almost none in Int J Surg Case Rep (Fig. 5F). In May 2025, the SCARE annual guidelines were published in a different journal that is not indexed on PubMed. Our data do not include citations to that version, and the share of case reports that cited SCARE, including in Int J Surg Case Rep and Ann Med Surg fell to near zero.

Self-citation alone does not explain this pattern. The NCBI database series is published in Nucleic Acids Res and also receives many citations from its own journal (Fig. 5C) (*21*). Most of these come from the journal’s annual database issue, where about 180 papers describe databases, many of which use NCBI resources (Fig. 5G). Of the journal’s 588 items that cited the series in 2010-25, 74% were in that issue, which accounts for the once-per-year spike in citations. The share of the series’ citations from Nucleic Acids Res fell from a high of 26% in 2006 to 4% in 2025 (Fig. 5H). Over its lifetime, the series received 7.9% of its citations from its own journal whereas the Int J Surg guidelines only received 7.1% because the bulk of that journal’s citations came from the sister case report journal (Fig. 5I). The issues at the Int J Surg highlight how citation practices can be used to inflate citation metrics.

### Journals are cited most from their home region

A journal’s citation rate also depends on location. We compared 11 pairs of society journals in the same field with roughly equivalent size, scope, and citation rates where one was based in the USA and one was outside the USA (Fig. 6A). In these cases, all of the journals from outside the USA were based in Europe. We divided each 2024 citation equally among the countries of the citing authors (see materials and methods). In every pair, the European journal drew a larger share of its citations from Europe than its US counterpart did. As an example, Circulation received 31% of its citations from the USA and 27% from Europe, and Eur Heart J received 15% from the USA and 49% from Europe.

**Fig. 6.**
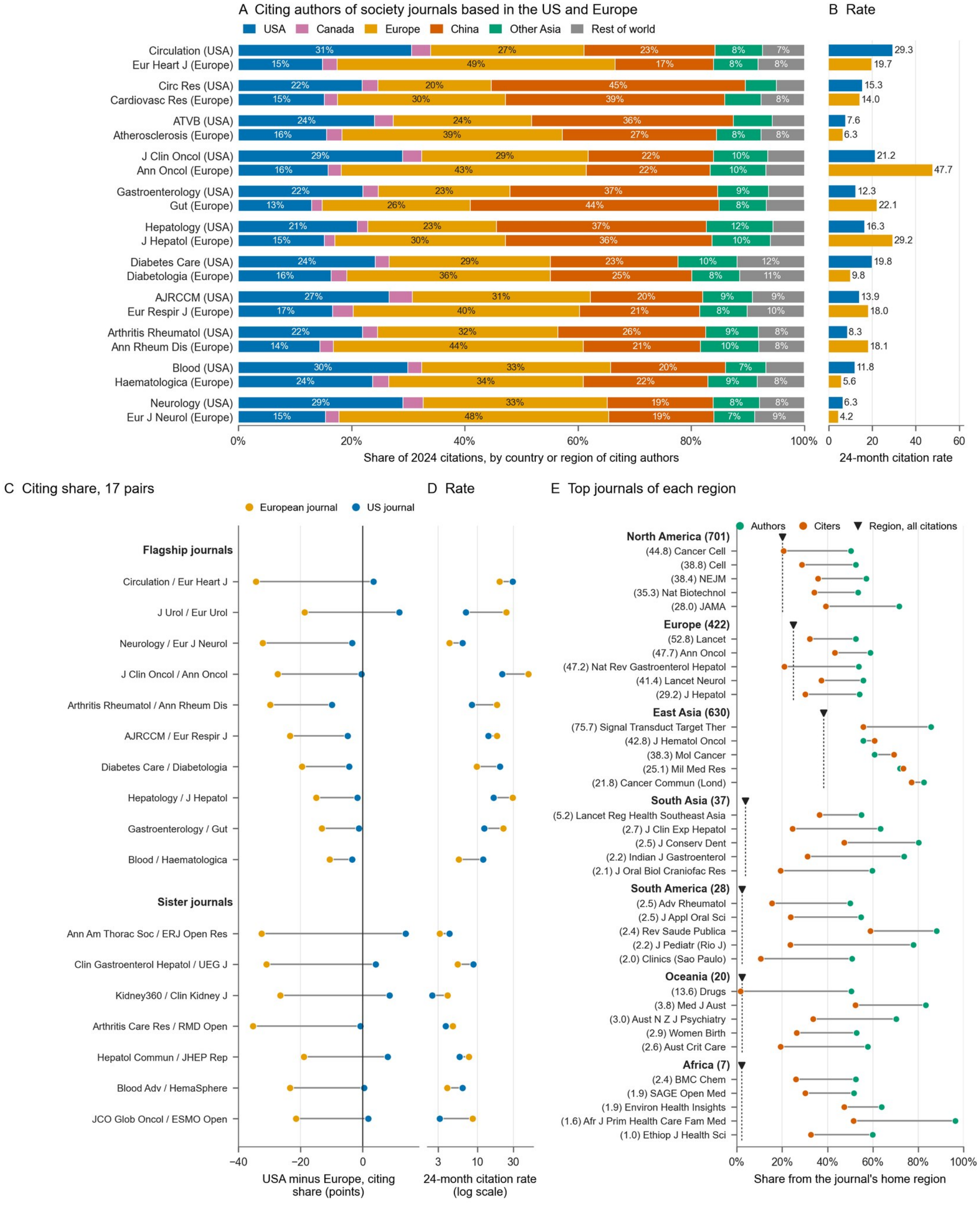
Journals are cited most from their home region. **(A)** Share of 2024 citations, to citable items from 2022-23, by the country or region of the citing authors, for 11 pairs of society journals based in the US (above) and Europe (below). **(B)** 24-month citation rate of each journal in A. **(C)** Share of citations from the USA minus share from Europe, for 10 pairs of flagship journals and 7 pairs of sister journals. Yellow, European journal; blue, US journal. **(D)** 24-month citation rate of each journal in C. Log scale. **(E)** The five highest-rate journals of each home region, the region of at least 50% of a journal’s authors. Green, share of authors from home; orange, share of citing authors from home; triangle and dotted line, the region’s share of all citations. In brackets, 24-month citation rate; after each region, its number of qualifying journals.

The difference in publication location did not affect one region’s citation rates. The US journal had a higher citation rate in 6 of the 11 pairs whereas the European journal did in the other 5 of 11 (Fig. 6B). Ann Oncol (Europe) had a rate of 47.7 compared to 21.2 for J Clin Oncol (USA). The same pattern held for 10 pairs of flagship society journals and 7 pairs of their sister journals (Fig. 6C). We subtracted the share of citations from Europe from the total of USA and Europe from 17 pairs of journals. In every pair the US journal’s USA-minus-Europe share was higher than the European journal’s, by 7 to 46 percentage points. Thus, despite a regional preference for citation, the citation rates did not favor one region over the other (Fig. 6D). The US journal had the higher rate in 4 of the 10 flagship pairs and 3 of the 7 sister pairs whereas the European journal had the higher rate in the other 6 flagship pairs and 4 sister pairs.

Authors in China now contribute a large share of citations to nearly all journals. In 5 of the 11 US journals from Fig. 6A, citing authors in China accounted for more citations than citing authors in the USA. From 2014 to 2024, the median share of citations from China across the 22 journals rose from 6% to 23%, and the median share from the USA fell from 28% to 21% (fig. S6). In absolute numbers, citations from China rose from 11,652 to 44,578, and citations from the USA fell from 49,446 to 37,196 from 2014 to 2024 (fig. S7).

The same home preference holds in every region (Fig. 6E). We examined the five journals with the highest rates in each of seven regions, and assigned each journal to the region of at least 50% of its authors. In 33 of 35 journals, the share of citing authors from the home region was larger than that region’s share of all citations. The black triangle and vertical dashed line indicates the region’s share of all citations (Fig. 6E). South Asia, South America, Oceania, and Africa contribute relatively few citations compared with East Asia, Europe, and North America. Although North America supplied 20% of all citations, 39% of citations to JAMA were from North America. Similarly, although East Asia supplied 38% of all citations it supplies 56% of citations to Signal Transduct Target Ther, and authors 86% of the papers. Thus, there is a regional preference in both authorship and citation practices.

## DISCUSSION

### Citation rates reflect factors beyond research quality

The JIF or 24-month rolling citation rate only answers a narrow question: how often others cite a journal’s recent papers. Our results demonstrate many factors influence the decision to cite a journal’s papers including conscious and unconscious decisions. These choices include the month of publication, the share of reviews published, recurring publication of reports, links between journals, and the location of readers. None of these choices is inherently wrong. Reviews help readers, guidelines improve reporting, and journals serve regional priorities; however, an evaluator may use the JIF as a measure of quality which can have positive or negative downstream effects. Earlier studies have documented and described cases where journals requested authors to cite their journal in order to raise its JIF (*12*, *13*).

Retractions can change citation metrics. Generally, the act of retracting a published paper is viewed as correcting the publication record; however, there are many reasons for retractions and diverse opinions about how retractions affect authors, journals, publishers, and the scientific enterprise (*22*). In 2023, retractions rose sharply when Hindawi retracted thousands of papers en masse (fig. S8, A and B). From 2015 to 2023, Hindawi retracted 646 papers per 10,000 citable items, compared to 208 for Spandidos and 68 or fewer for every other large publisher (fig. S8C). PLoS One had the most retractions of any journal, but this is against the backdrop as one of the largest journals by total annual publications and only accounted for 0.4% of its items (fig. S8D). In several Hindawi journals, retractions were 21% to 39% of all items (fig. S8D). Retracted papers are cited with similar regularity as non-retracted papers leading up to their retractions (fig. S8E). While citations to retracted papers decline in the year of the retraction and continue declining after that, they are still cited and received 28% of the citations of matched control papers five years after retraction (fig. S8E). In the 3 years after retraction, they received 36% to 45% of the citations of their controls (fig. S8F). Thus retraction cuts a paper’s citations by more than half but does not stop them entirely, and retracted papers still count toward their journals’ citation rates if they occur during the timeframe counted by the citation rate.

Open data let anyone examine journal publication and citation metrics. There are several factors, which we have highlighted here that can affect a journal’s citation rate. Before the widespread availability of these data, it was necessary to collect, compile, and analyze these data to determine publication metrics like a JIF-style citation rate. We built IMPACT as an interactive site to analyze data from scientific publications at the level of region, country, publisher, journal, publication, author, and citation. Our goal was to democratize the ability to examine publication data and metrics for the scientific community and the public.

What we have included in this article and on the IMPACT interactive dashboard have limits. PubMed primarily indexes biomedical science publications. Thus, the findings here are limited and do not include much data from other fields including chemistry, engineering, physics, mathematics, ecology, social sciences, economics, and others. Compared with Clarivate, Google Scholar, and others, the data here are limited to PubMed-indexed papers and do not compile citations to PubMed-indexed articles from non-PubMed-indexed sources such as dissertations, lay press, or textbooks. The values here are therefore likely to be lower than Clarivate’s trademarked JIF calculation, and we do not compare them with Clarivate’s data. Publishers and indexers assign the publication types that define citable items, and they do not assign them the same way in every journal. Before about 2014, PubMed recorded only the first author’s affiliation, so our geographic counts before then use first authors only. We do not remove self-citations. The newest months in the online IMPACT dashboard are incomplete because citation rate metrics are lagging and new citing papers reach the citation data with a delay. There are also many behavioral factors that affect publishing and citation practices which we do not examine here. Journals are bound to adhere to publisher requirements. Some journals are affiliated with scientific societies and are staffed with part-time editors. Some editors are full-time paid employees of the publishing company. Some journals publish weekly while others publish annually. Some publishers have transitioned from print publications to online-only. Some publishers offer open-access publication while others require it. Publication fees at different journals, even within the same publishing group can vary widely, and undoubtedly have an impact on publication decisions by both authors and editors. These factors and other unknown factors not described here should be further evaluated. We hope that the online IMPACT dashboard can facilitate these types of examinations in the future.

## MATERIALS AND METHODS

### Data sources

We built the database from three public sources. PubMed records came from the 2026 annual baseline of MEDLINE/PubMed and every daily update file released after it (23). We read the baseline files and then the update files in the order they were released, because an update file can replace or delete a record that an earlier file delivered. From each record we kept the PMID, the journal’s linking ISSN, the publication date, the title, every publication type, whether the record has an abstract, its page range, its DOI, and every author with that author’s affiliations. Each record belongs to the journal named by its linking ISSN (ISSN-L), which joins the print and electronic versions of a title; where a record has no linking ISSN we used its electronic and then its print ISSN.

Citation links came from the NIH Open Citation Collection (15), loaded from the January 2026 iCite database snapshot (24) and extended each week through the iCite interface for papers added since. Both the citing and the cited paper are PubMed records, so a citation is counted only between PubMed-indexed papers. Retracted papers came from PubMed and from the Retraction Watch Database, created by the Center for Scientific Integrity and made openly available by Crossref (25); we downloaded it on 31 October 2026.

We kept papers published from 2003 to 2026 in 8,631 journals: 25.6 million papers and 550 million citations. Papers from 2003 and 2004 are needed only to fill the 24-month windows of the first rates, in January 2005. The analyses use the data as they stood on 2 November 2026.

### Dates of papers and of citations

A paper’s publication date is its electronic publication date when PubMed records one, and otherwise the date of its journal issue, including the year and first month of a free-text date such as "2023 Jan-Feb". PubMed gives some papers a year without a month. Our parser places these papers in June, so every analysis of publication month omits June, and an even spread over the remaining 11 months puts 3 of 11 months, or 27%, in January to March.

iCite gives the year of a citation but not its month. Every citing paper is a PubMed record, so a citation’s month is the publication month of the citing paper. A paper’s age at a citation is the number of months from its own publication month to the citing paper’s month, so a citation in the month of publication is at age 0.

### Document classes and citable items

Each paper receives one document class from its full list of PubMed publication types. The classes apply in this order, and the first match wins: erratum (Published Erratum, Retraction of Publication, Retraction Notice, Expression of Concern), guideline (Practice Guideline, Guideline, Consensus Development Conference), review (Systematic Review, Meta-Analysis, Review), case report (Case Reports), editorial (Editorial), letter (Letter, Comment, Editorial Comment), other (News, Biography, Obituary, Interview, Portrait, Congress) and research article (Journal Article). A paper with none of these types is "other". "Retracted Publication", PubMed’s tag on a retracted paper itself, does not change its class.

PubMed also types some front matter as Journal Article. A paper typed only as a research article that has no abstract becomes commentary, which is not citable, when it is two pages or shorter or when iCite marks it as not a research article. A paper with an abstract keeps its PubMed class, and a missing page count or iCite value is not taken as evidence.

Research articles, reviews, case reports and guidelines are citable items. Letters are not, so research letters that journals publish under that type are not counted. Citations made by errata, retraction notices and expressions of concern count toward no measure in this paper, because such a notice cites the paper it corrects, withdraws or flags rather than using it.

### Citation rates

For a month M, the 24-month citation rate divides the citations made in the 12 months that end at M by the number of citable items published 12 to 35 months before M. The numerator counts only citations to those items, so the same papers are in the numerator and the denominator. For M = April 2025, the items are those published from May 2022 to April 2024, and the citations are those made from May 2024 to April 2025. The research-only rate uses research articles alone in both the numerator and the denominator.

The JIF-style rate for year Y divides the citations made in Y to citable items published in Y − 1 and Y − 2 by the number of those items. It follows the published formula of the Journal Impact Factor, but it uses our citations and our citable items, and its numerator counts only citations to citable items, whereas the Journal Impact Factor also counts citations to other items. We did not use Clarivate’s values, and the rates in this paper are not estimates of them. The December reading of the 24-month rate equals the JIF-style rate for that year.

The newest months are incomplete, because citing papers reach PubMed and iCite with a delay. We call a month settled when its citation window ended at least 12 months before the data were drawn, and figures use settled months unless they say otherwise. The 24-month rate in the text and figures is read at November 2025 unless stated.

To compare single papers, we counted the citations each rate gives one paper. A calendar-year rate counts a paper published in month m (1 for January) at ages 13 − m to 36 − m: ages 12 to 35 for a January paper and 1 to 24 for a December paper. A paper is in 24 monthly readings of the 24-month rate, and each reading counts 12 months of its citations, so a citation at age k is in min(k, 12, 36 − k) readings. We weighted each citation by that number divided by 12, which gives the paper’s citations per year in the 24-month rate (Fig. 2C and fig. S3D).

### Publishers

We assigned each paper to a publisher by the prefix of its DOI (for example, 10.3390 for MDPI and 10.3389 for Frontiers) and grouped prefixes by their current owner, in every year. Elsevier includes Cell Press and the Lancet journals; Springer Nature includes Nature Portfolio, Springer, BMC and Cureus, which it bought in December 2022; Wiley includes Hindawi, which it bought in January 2021; Taylor & Francis includes Dove; and Wolters Kluwer includes Medknow. A society’s own prefix stays with the society, even when a commercial publisher prints its journal. A paper with no DOI took its journal’s publisher when one publisher held at least 80% of that journal’s DOIs. Nature Portfolio and Cell Press are shown separately in Fig. 1, F and G, because each is a family of journals built around a flagship. In Fig. 1, F to J, and fig. S2, D to F, journals are grouped as flagship, journals carrying the flagship’s name, review journals, the next tier, newer broad journals, the largest high-volume journal and all others; for MDPI and Frontiers the next tier is the next four journals by size in 2023-25.

### Countries, regions and institutions

A parser reads the place from the end of each affiliation, segment by segment, and stops at the first segment that names no place, so a place name inside an institution’s name is not read. It recognizes country names and common variants, names in the country’s own language, three-letter country codes, US state names and postal codes, and US ZIP codes checked against their state. A US state or ZIP code without a country counts as the USA. An affiliation that stops before the country is placed by its last segment only when that city nearly always means one place in affiliations that do name a country. China includes Hong Kong and Macau. The regions of Fig. 6E are defined in table S1.

Until about 2014, PubMed recorded only the first author’s affiliation. To compare periods on the same footing, Fig. 1, A to D, assigns each paper to the country and institution of its first author’s first-named affiliation. Shares are of papers with a known country. Institutions in Fig. 1, A and B, are those with at least 0.01% of all PubMed citable items in the period (1,159 in 2001-05 and 1,410 in 2021-25).

An institution’s name is read from the segments before the place: of those that name an institution rather than a department, the most organization-like, preferring the rightmost. Names were then merged by rules and by a table built from the largest names. Merges join spellings and languages, former names, schools, colleges and faculties inside a university, and joint names, which go to the first-named institution. A hospital counts with a university when its name carries the university’s name, or when at least 10% of its papers list that university in the same affiliation and that university is listed at least five times as often as any other. Hospitals that pass neither test keep their own names, as do the institutes of national bodies such as the Max Planck Society and the NIH, and campuses whose main country differs from that of their parent.

For fig. S1 we used every author’s affiliations from 2021 to 2025, when PubMed records them all. Each institution counts once on each paper that lists it, so a paper with three institutions counts three times. We used these counts rather than papers because flagship papers list more institutions. Large institutions are the 2,190 with at least 1,000 PubMed papers in those years, and an institution’s region is the country most often given with its name. For the random draws in fig. S1B, we drew the same number of institutions on papers as each flagship has, from the counts of all journals (a multinomial draw), and took the mean of 30 draws. Hospitals that keep their own names include Memorial Sloan Kettering, Mayo Clinic and NewYork-Presbyterian; Cleveland Clinic Abu Dhabi is an example of a campus kept apart. Institutions with no flagship paper are not drawn in Fig. 1, A and B (368 in 2001-05 and 611 in 2021-25).

### Publication month

The month analyses use citable items published from 2014 to 2021, with their citations counted by age up to 71 months. Fig. 2, A to D, and fig. S3, C and D, use the papers published from 2014 to 2019, which have all reached 71 months: 4,366,703 research articles and 639,868 reviews. For Fig. 2D, we computed from the mean citation curve of each class the citations a calendar-year rate would count if the paper were published in each month, relative to their mean over the 11 months. Because the curves are means, highly cited papers weigh more, as they do in a journal’s rate.

For Fig. 2B, we paired January and December papers from the same journal, year and class (research article or review) whose citations at ages 36 to 71 months were at least 20 and differed by no more than 8% of the larger count. Within each journal, year and class, we walked the January and December papers in order of these citations and paired each paper at most once, which gave 18,718 pairs. Matching on ages 36 to 71 uses months after both of the windows compared, so neither result is built in.

For Fig. 2E, we took the 4,813 journals with at least 300 citable items published from 2014 to 2021 and at least 500 citations counted by the JIF-style rate. For each journal we computed the citations the JIF-style rate counts at each paper’s actual month and divided them by the mean over all months; this is the journal’s gain from its months. We then shuffled publication months among the journal’s own papers within each publication year, 200 times, and recomputed the gain. Fig. 2E shows the actual gain minus the mean of the shuffled gains, and a journal’s z score is that difference divided by the standard deviation of the shuffled gains. fig. S4A shows the largest gains and losses among journals with at least 2,000 items and |z| ≥ 3.

For fig. S4B, we compared each journal’s share of reviews published January to March with its share of other citable items, in a 2 × 2 table, by Fisher’s exact test, for the 4,324 journals with at least 20 reviews, and controlled the false discovery rate at 5% across journals (26). Named journals have the largest differences among those with at least 100 reviews and 100 other items and a significant difference. For fig. S4C, we moved each paper 6 or 9 months later, wrapping within its publication year, and kept its citations by age unchanged.

For Fig. 2H, we took the eight annual reports and guideline series in table S1, found each one’s report with the most citations counted by the JIF-style rate, and moved that report to each month of its own year with its citations by age unchanged. We recomputed the report’s counted citations, its journal’s JIF-style rate in the year the report counts most, and the journal’s mean 24-month rate in that year. For fig. S4D, we did the same for one paper in each of the four journals with the largest losses in fig. S4A: among the journal’s 40 most-cited items published July to December in 2014-21, the one whose counted citations rise most if it is moved to January.

Fig. 2F compares, for the 4,748 journals with at least 100 items, the JIF-style rate for 2022 with the mean of the twelve monthly readings of the 24-month rate in 2022. Fig. 2G gives, for each pair of consecutive publication years, the Spearman correlation between journals’ rates for one year’s papers and their rates for the next year’s papers, for journals with at least 50 items in both years. The dashed lines repeat this without COVID-19 papers, identified as papers from 2019 to 2022 whose titles contain "COVID", "SARS-CoV-2", "coronavirus", "pandemic" or "2019-nCoV". fig. S3D gives the Spearman correlation between the citations each rate counts and the citations at ages 36 to 71 months to the same papers, for single papers and for journals, computed for each publication year from 2014 to 2019 and averaged. In Fig. 2G, leaving out COVID-19 papers raises the correlation for 2019 to 2020 from 0.905 to 0.949 for the JIF-style rate and from 0.905 to 0.952 for the 24-month citation rate.

### Reviews and journal pairs

Fig. 3, A and B, compares each journal’s 24-month rate for all citable items with its research-only rate at November 2025, for the 2,533 journals with at least 200 citable items, 100 research articles and a rate of at least 1 in that window. The change is the ratio of the two rates minus 1. A journal’s review share is reviews as a share of its citable items in the window. We fitted a least-squares line of the change on the review share, and marked journals whose height above the line of equal change and share was more than 1 SD from the mean height. Fig. 3, C to G, and fig. S2B count reviews and their citations by publisher as described above; citations to reviews are counted in the year they were made, whatever year the reviews were published. The flagship and sibling pairs (Fig. 3H) and the pairs of society and high-volume journals (Fig. 3I) were chosen by hand and are listed in table S1, because the data do not record which journals belong to a family or a society. In Fig. 3I, the six high-volume journals with the most reviews in 2023-25 are shown of the eight pairs. Fig. 3B names the reference journals except PLoS One, the 15 journals with over 58% reviews or a change over +100%, and the three journals furthest above and the three furthest below the fitted line among journals in PubMed since at least 2017. The 1 SD bands hold 203 journals above and 188 below. Signal Transduct Target Ther (+343%) is drawn at the top of the axis. In Fig. 3H and I and fig. S5, a rate is drawn once a journal’s 24-month window has filled.

### Top papers, recurring series and guidelines

For Fig. 4A, a journal’s top-paper share is the citations made in 2024 to its most-cited citable item from 2022-23, divided by all citations made in 2024 to its citable items from those years, for the 5,528 journals with at least 50 citable items and 100 citations. A rate without a paper (Fig. 4C) removes the paper from both the numerator and the denominator, as do the rates without guidelines and without series (Fig. 4, F and G).

A series is a set of citable items in one journal whose titles match after normalization and that appear in at least three different years. To normalize a title, we lowercased it, removed text in brackets or parentheses, numbers and punctuation, and removed the words update, updated, edition, revised, revision, version, part, report, annual and year, ordinal endings and roman numerals up to x. Titles of two or three words had to repeat in at least five different years, so that short generic titles are not joined; titles of one word were not used. This found 3,515 series holding 24,478 papers. Fig. 4E merges the title variants of one report, such as the several titles of GLOBOCAN. Guidelines are the items in the guideline class. Fig. 4F uses the 1,847 journals with at least 300 citable items and reference lists for at least half of them. Fig. 4G uses journals with at least 100 citable items and 500 citations at December 2024. Series and guidelines barely overlap: 771 items, 2.4% of guidelines, are in a series. Fig. 4G shows the 11 journals with the largest fall in their December 2024 rate without guidelines or series, CA Cancer J Clin, which is below the item minimum, as the extreme case, and six reference journals (JAMA, NEJM, Lancet, Nature, Science and Cell).

### Citing journals

For Fig. 5A, for each of the 2,457 journals with at least 100 citable items and 500 citations, we computed the share of the citations made in 2024 to its citable items from 2022-23 that came from its largest citing journal other than itself, and the share that went to its single most-cited item. For each series, we ranked the journals that cite it by their share of the series’ lifetime citations (Fig. 5, C and I). Int J Surg’s guidelines are its 15 papers of the SCARE, PROCESS and STROCSS series. Fig. 5, D to G, gives the share of a journal’s citable items in each quarter that cite a series, for quarters with at least 15 items. In Fig. 5A, the named journals are the top three on the horizontal axis, the top two on the vertical axis and the top two on both together. SCARE 2025 appeared in Premier Journal of Science, which PubMed does not index, so citations to it are not in these data; 98% of Int J Surg Case Rep papers that cite these guidelines cite exactly one of them. In Fig. 5G, 438 (74%) of the 588 Nucleic Acids Res items citing the NCBI series in 2010-25 are in its annual database issue, about 180 papers describing databases, where 16% of items cite it, against 0.6% of the journal’s papers outside its database and web server issues; most smaller bumps are the web server issue. PubMed dates the database issue to about November through the 2017 issue and to January after it, so the spikes move from the fourth to the first quarter and 2017 has none.

### Citing locations

Each citation was assigned to the distinct countries of the citing paper’s authors and divided equally among them, so a citing paper with authors in two countries gives half a citation to each. Citing papers with no located author were omitted. Fig. 6, A to D, uses the citations made in 2024 to citable items from 2022-23; figs. S6 and S7 use the citations in each year to citable items from the two previous years, from 2014, when PubMed began to record every author’s affiliation. The journal pairs are listed in table S1. In Fig. 6C, the difference is the share of citations from the USA minus the share from Europe. For Fig. 6E, a journal’s home region is the region of at least 50% of its papers’ authors, not where it is published. Journals needed at least 100 citable items and 200 citations, a location for at least 80% of their authors and of their citing authors, and reference lists for at least half of their items. A region’s share of all citations is computed over all journals in the same way.

### Retractions

Retracted papers are those that PubMed tags as Retracted Publication and those that the Retraction Watch Database lists as retracted, matched by PMID or DOI: 37,389 papers. The date of retraction is the Retraction Watch date, or, failing that, the date of a PubMed retraction notice linked to the paper by its title ("Retracted: <title>" or "Retraction note to: <title>"), within the same journal or, failing that, anywhere in PubMed. Rates per 10,000 citable items (fig. S8C) use the citable items published from 2015 to 2023, for every publisher with at least 20,000 such items.

Each retracted citable item retracted after its publication year has up to five control papers: non-retracted citable items from the same journal, publication year and class whose citations before the retraction are closest to the retracted paper’s. The distance is the absolute difference in log(1 + citations from publication to the year before retraction) plus the absolute difference in log(1 + citations in the year before retraction); controls farther than 0.3 are dropped, and ties are broken at random. fig. S8E uses the 1,598 papers retracted from 2010 to 2019 at least 4 years after publication, so the same papers appear at every point, with citations through 2024. A retracted paper’s share of its controls’ citations is the mean citations of the retracted papers divided by the mean of their controls’.

### Statistics

The results are descriptive counts, shares and rates over all papers that meet each stated criterion, not samples. Correlations are Spearman rank correlations. Fisher’s exact tests are two-sided, with the Benjamini-Hochberg procedure across journals (26). Confidence intervals for means are 1.96 standard errors, and percentile bands are computed from the papers at each point. Random draws and shuffles use fixed seeds, so every number can be reproduced from the code.

### Software and availability

All analyses use Python 3.13 and SQLite, with NumPy (27), SciPy (28) and Matplotlib (29). The code that builds the database, the rates and every figure is at https://github.com/dantyrr/IMPACT, and the version used for this paper is archived at Zenodo, https://doi.org/10.5281/zenodo.24095909 (30). The monthly rates for every journal can be browsed at https://dantyrr.github.io/IMPACT.

### Use of AI-assisted tools

A large language model (LLM)-assisted tool (Claude [Anthropic]) was used to help write the code and debug analysis. The author checked all code, numbers and text and takes responsibility for them.

## Author contributions

D.J.T. designed the study, wrote the code with assistance from LLMs, analyzed the data, and wrote the paper.

## Data, code, and materials availability

All data come from public sources: the PubMed baseline and update files, the NIH Open Citation Collection through iCite, and the Retraction Watch Database through Crossref. The code is available at https://github.com/dantyrr/IMPACT and is archived at Zenodo (30). The data used for each figure are in data S1, and the monthly rates for all journals are at https://dantyrr.github.io/IMPACT.

## Supplementary Materials

**Fig. S1.**
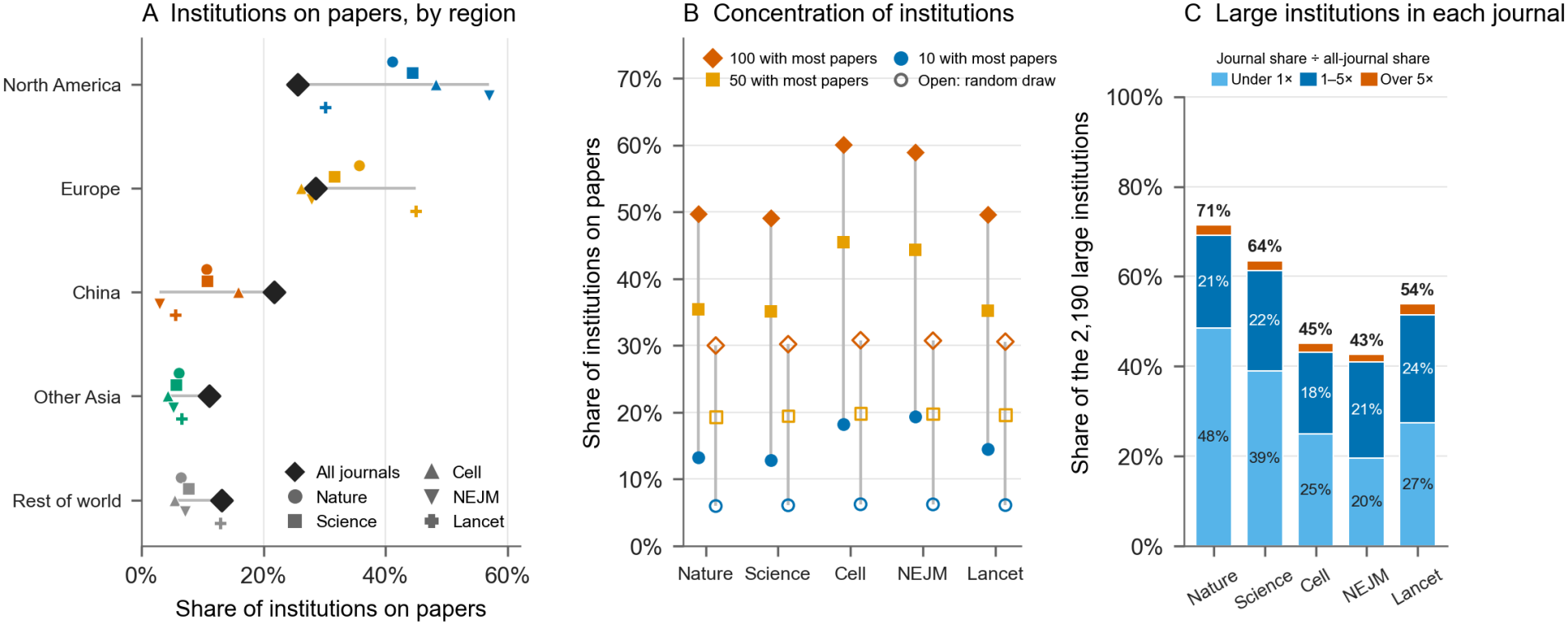
Flagship journals draw on a narrow set of institutions. **(A)** Each region’s share of institutions on papers in 2021-25, in all PubMed journals (diamonds) and in each of five flagships (one marker each: Nature, Science, Cell, NEJM and Lancet), for 2,190 institutions with at least 1,000 PubMed papers in those years. Each institution counts once on each paper that lists it. China has 22% in all journals and 3% to 16% in each flagship. **(B)** Share of each journal’s institutions on papers that belong to the 10, 50 and 100 institutions with the most papers in that journal (filled), against a random draw of the same size from all journals (open, mean of 30 draws). The 10 institutions with the most papers take 13% to 19% in each flagship, against 6% in a random draw. **(C)** Share of the 2,190 institutions with at least one paper in each journal (43% to 71%), split by the institution’s share in that journal divided by its share in all journals: under 1×, 1× to 5× and over 5×. Counting and the merging of institution names are described in materials and methods.

**Fig. S2.**
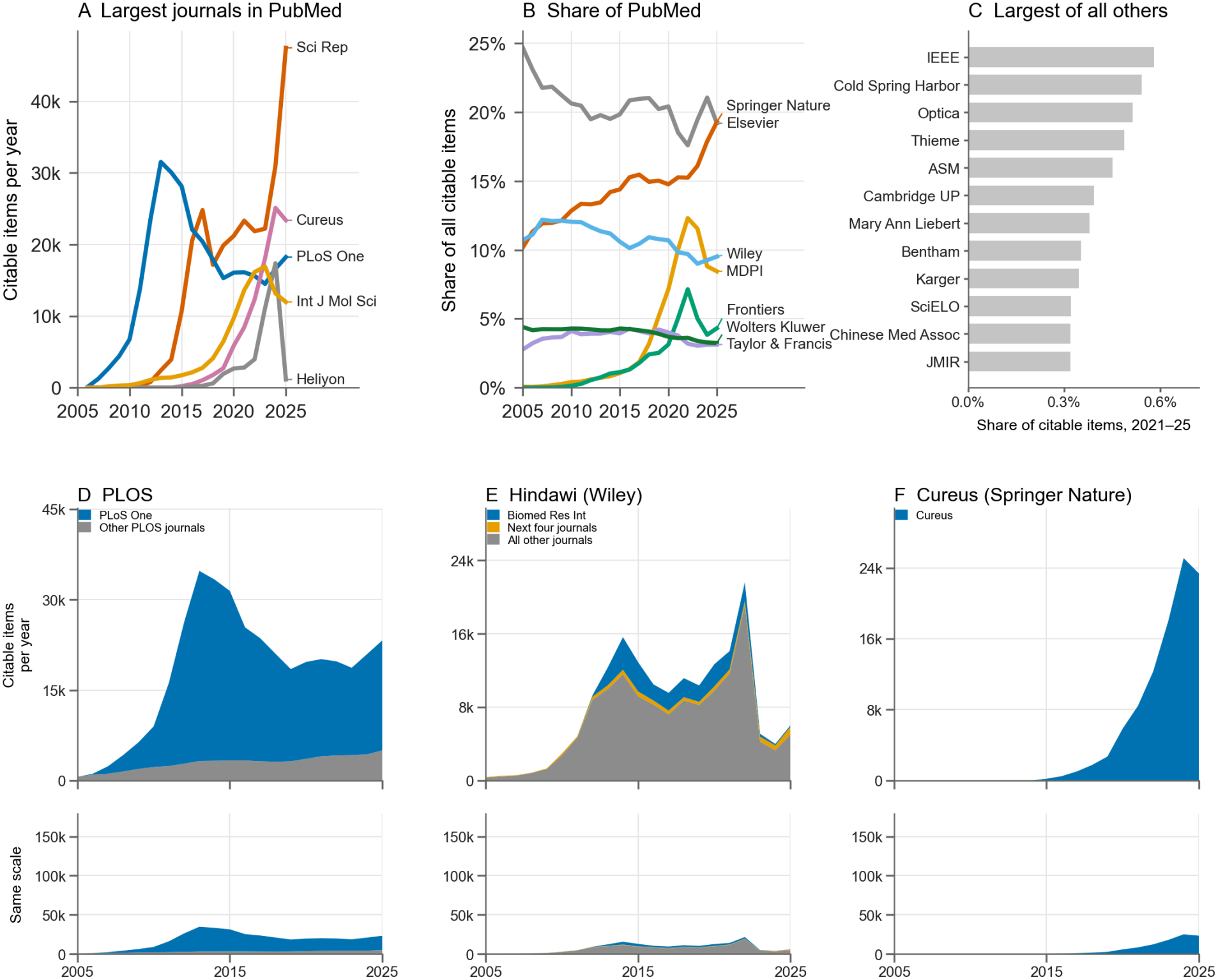
The largest journals and publishers in PubMed. **(A)** Citable items per year for the five largest journals by peak year, preprint servers left out, each in its own color. **(B)** Each publisher’s share of all PubMed citable items per year, for the seven publishers in Fig. 3C, grouped by owner as in Fig. 1E. **(C)** The twelve largest publishers inside "all others" in Fig. 1E, as a share of all citable items in 2021-25. Each is one DOI prefix, named from its largest journals; Cold Spring Harbor is mostly bioRxiv. **(D to F)** Citable items per year at PLOS, Hindawi and Cureus, the three publishers or journal lists not shown in Fig. 1, F to J, stacked by journal group. Upper plot, its own scale; lower plot, the one scale of Fig. 1, F to J. Hindawi is split into its largest journal in 2023-25, the next four and all others. Cureus is one journal, bought by Springer Nature in December 2022; Wiley bought Hindawi in January 2021.

**Fig. S3.**
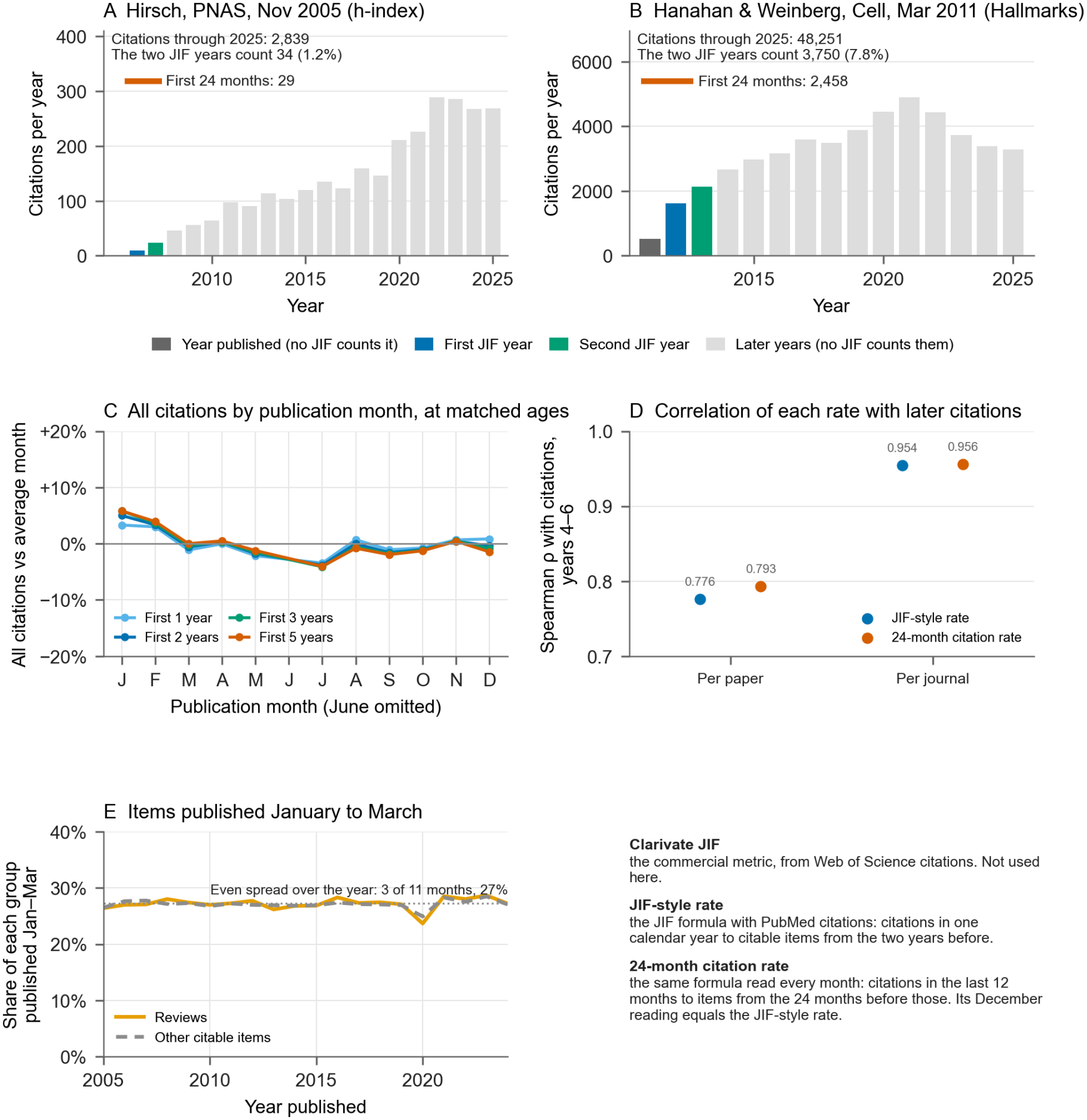
Further detail on publication month. **(A and B)** Citations per year through 2025 to Hirsch’s paper (PNAS, November 2005) (16) and to Hanahan and Weinberg’s review (Cell, March 2011) (17). Dark gray, the publication year; blue and green, the first and second JIF years; light gray, later years; orange bar, the first 24 months after publication. The two JIF years hold 1.2% and 7.8% of each paper’s citations. **(C)** Mean citations in the first 12, 24, 36 and 60 months after publication, by publication month, relative to the average month, for the 4,366,703 research articles in Fig. 2A. At 60 months, December papers have 93% of January papers’ citations. **(D)** Spearman correlation of the citations each rate counts with citations at 36 to 71 months to the same papers, per paper and per journal, averaged over publication years 2014-19. **(E)** Share of reviews, and of other citable items, published January to March each year, 2005-24, in 8,505 journals. Dotted line, 27%, an even spread with June omitted. June is omitted from C and E.

**Fig. S4.**
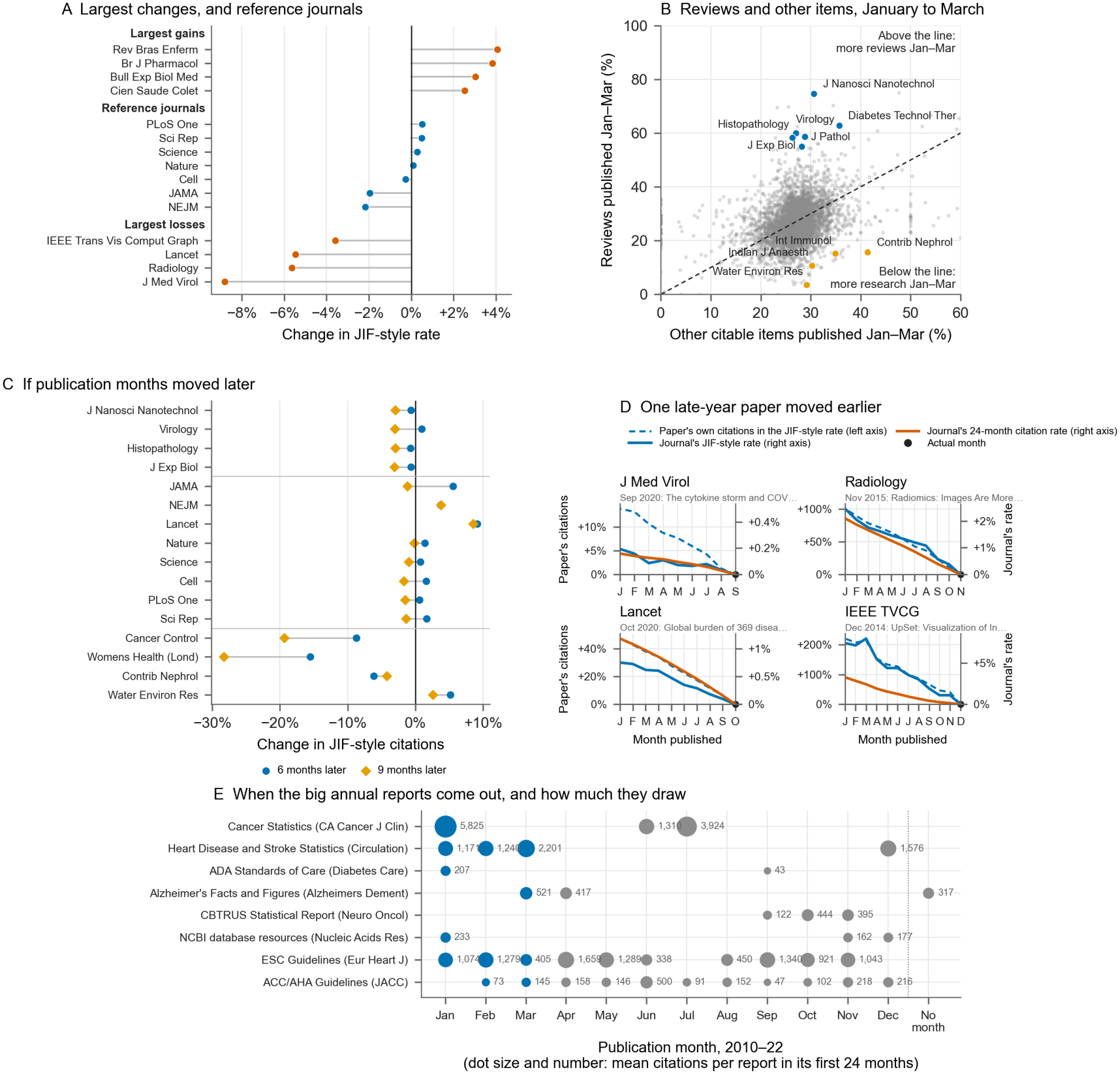
Further detail on publication timing. **(A)** The measure in Fig. 2E for the four largest gains and losses among journals with at least 2,000 items and |z| ≥ 3, and for the reference journals. **(B)** Share of reviews against share of other citable items published January to March, 2014-21, for 4,324 journals with at least 20 reviews. Dashed line, equal shares. Named, the largest significant differences; blue, more reviews early; yellow, more late. Journals beyond 60% on the x axis are not shown. **(C)** Change in citations counted by the JIF-style rate if every paper moved 6 or 9 months later within its year, for the four journals with the most reviews early in B (top), reference journals (middle) and the four with the most late (bottom). **(D)** As in Fig. 2H, for one paper in each journal with the largest losses in A. Dashed, the paper’s counted citations (left axis); blue and orange, the journal’s JIF-style and mean 24-month rates (right axis); dot, the actual month. **(E)** Publication month of the eight series in table S1, 2010-22; dot size and number, mean citations per report in its first 24 months. June is omitted from A to C.

**Fig. S5.**
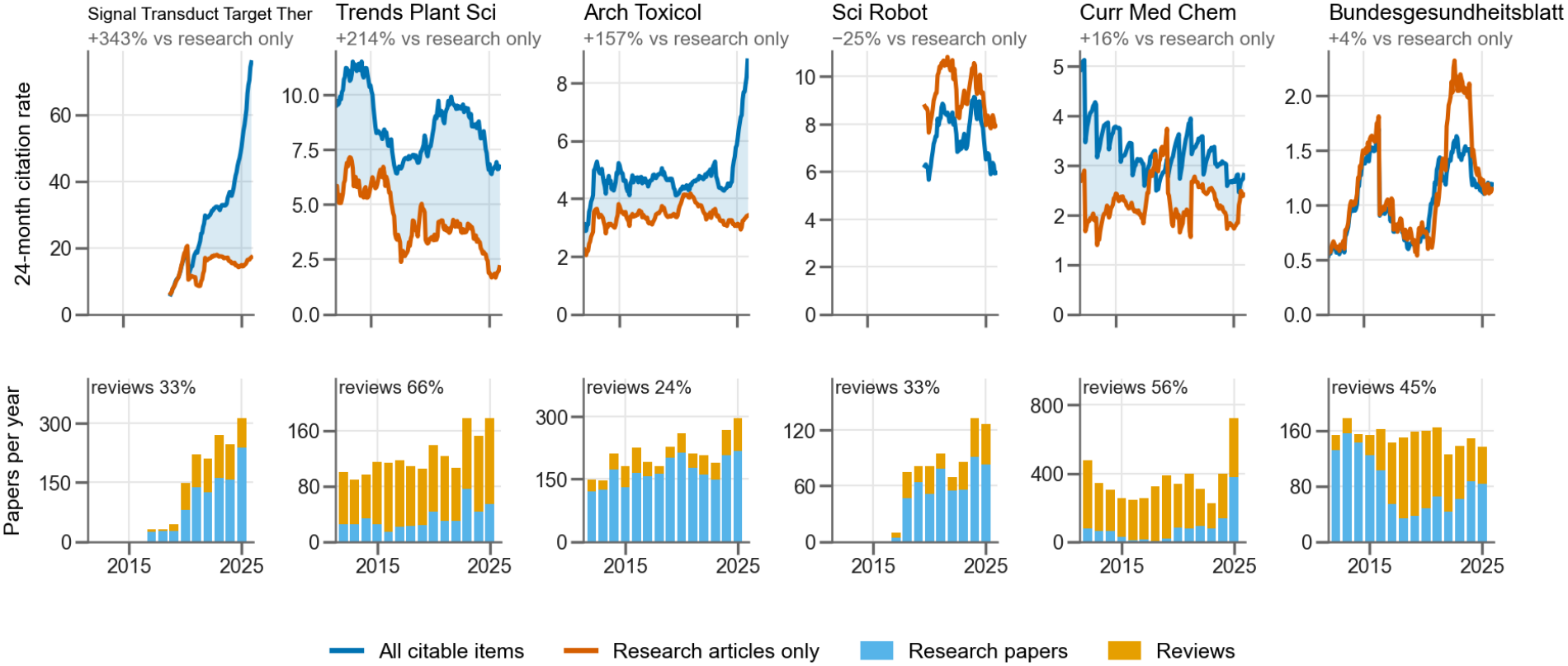
Rates and papers per year for the six journals named in Fig. 3B. For the six journals named in Fig. 3B: 24-month citation rate for all citable items and for research articles only (shading, the difference), above research papers and reviews published per year. Above each pair, the change at November 2025; in each bar panel, reviews as a share of research papers and reviews in 2023-25.

**Fig. S6.**
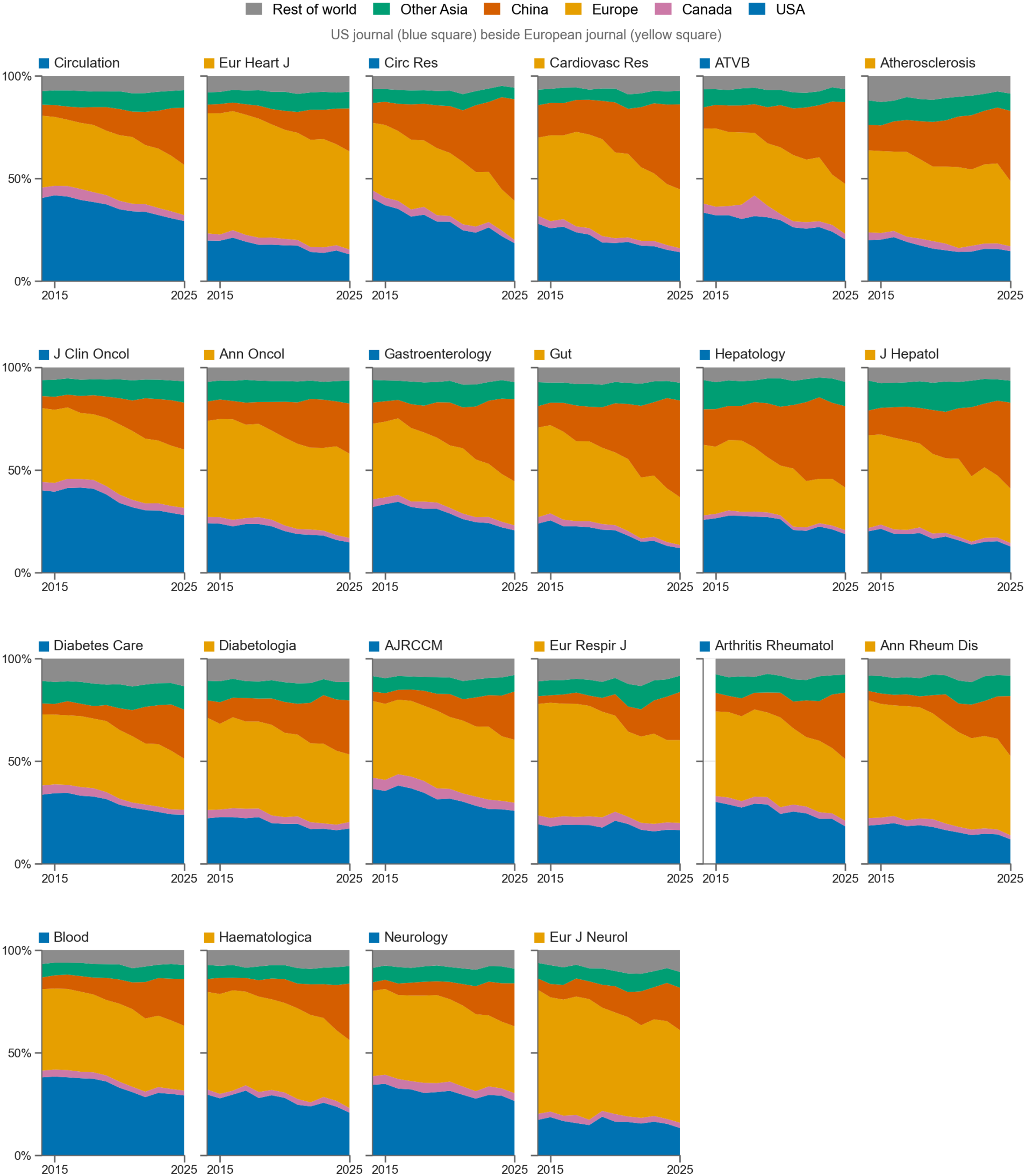
Where citations to society journals come from, by year. Share of citations in each year, to citable items from the two previous years, by the country or region of the citing authors, for the 11 pairs in Fig. 6A, 2014-25. Citations are split as in Fig. 6A. Years before 2014 are left out because PubMed then recorded only the first author’s affiliation. Across these 22 journals the median share from China rose from 6% in 2014 to 23% in 2024, and the median share from the USA fell from 28% to 21%. Arthritis Rheumatol starts in 2015 because it took that name in 2014. 2025 citations are still arriving.

**Fig. S7.**
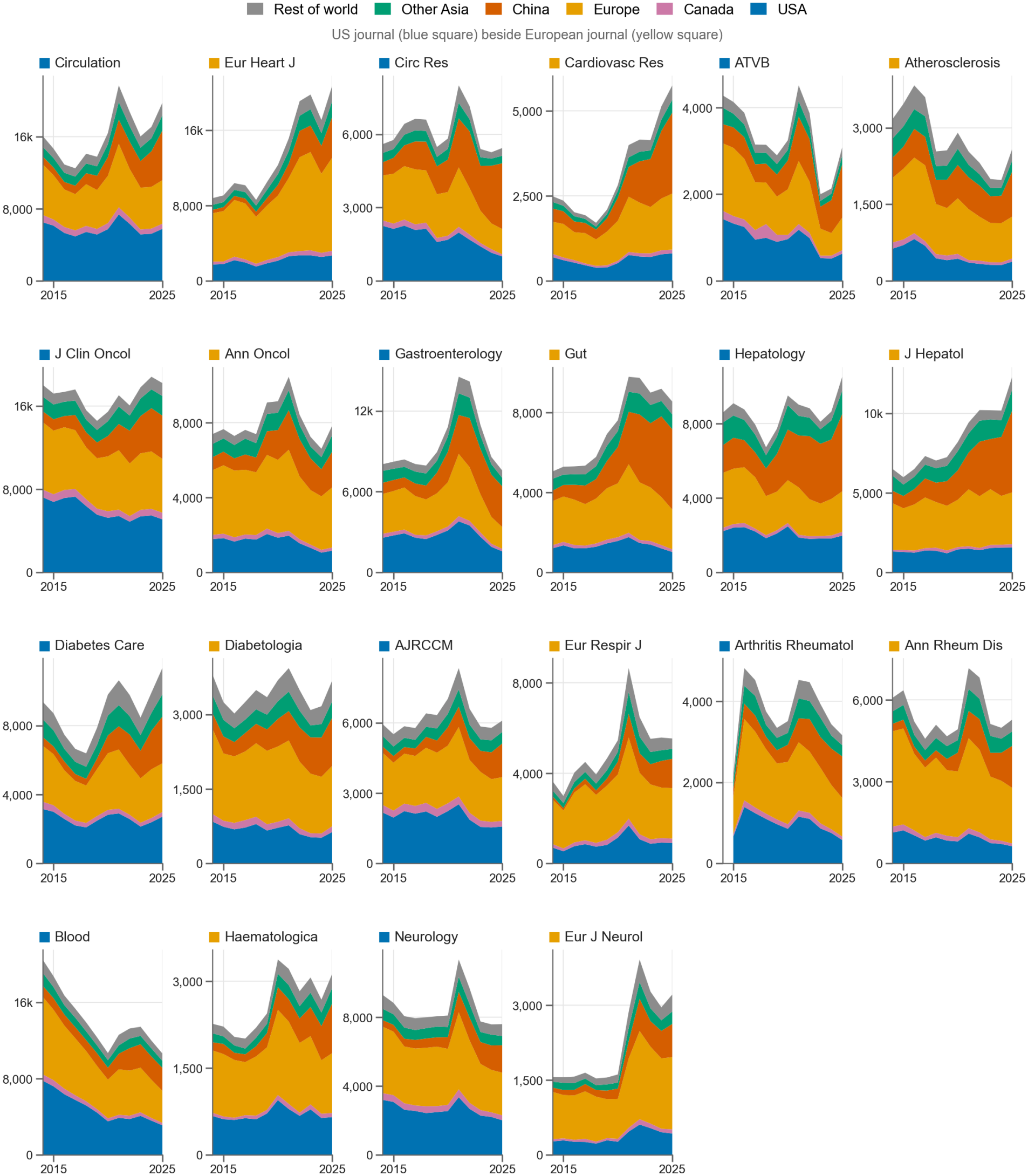
Citations to society journals by region, in numbers. Citations in each year, to citable items from the two previous years, by the country or region of the citing authors, for the 11 pairs in Fig. 6A, 2014-25. Each journal has its own scale. Citations are split as in Fig. 6A, and citations with no located author are left out. Across these 22 journals, citations from China rose from 11,652 in 2014 to 44,578 in 2024, and citations from the USA fell from 49,446 to 37,196. Arthritis Rheumatol starts in 2015 because it took that name in 2014. 2025 citations are still arriving.

**Fig. S8.**
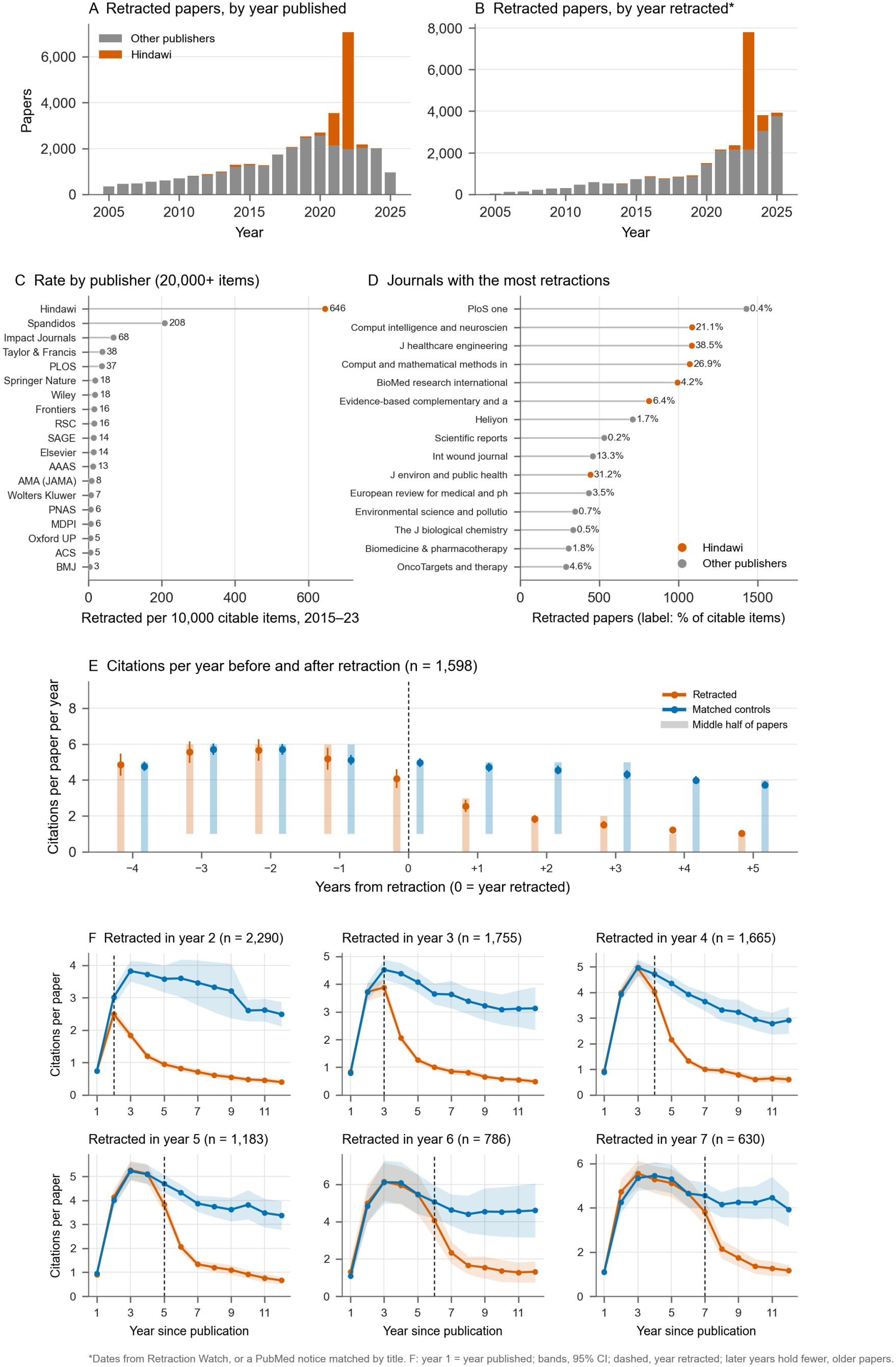
Retracted papers lose most of their citations, but not all of them. **(A and B)** Retracted papers by year published and by year retracted; orange, Hindawi. **(C)** Retracted papers per 10,000 citable items published 2015-23, for every publisher with at least 20,000 items, grouped by owner as in Fig. 1E. Hindawi (646) is shown apart from the rest of Wiley (18); together they would be 82. **(D)** The 15 journals with the most retractions. Labels, retracted papers as a share of the journal’s citable items; orange, Hindawi. **(E)** Mean citations per paper per year around retraction for 1,598 papers retracted 2010-19 at least 4 years after publication, and their matched controls. Dots, means; lines, 95% confidence intervals; shading, 25th to 75th percentiles. Five years after retraction, papers have 28% of their controls’ citations. **(F)** Mean citations per paper by year since publication, by year of retraction, with the same controls. Dashed line, the year retracted; bands, 95% confidence intervals. Points with fewer than 100 papers are not drawn. In the 3 years after retraction, papers receive 36% to 45% of their controls’ citations.

**Table S1.** Journals, reports and regions named in the analyses.

| **Set** | **Used in** | **Journals or members** |
|---|---|---|
| Reference journals | Figs. 2 to 4, figs. S4 and S5 | JAMA, NEJM, Lancet, Nature, Science, Cell, PLoS One, Sci Rep |
| Flagship journals | Fig. 1, fig. S1 | Nature, Science, Cell, NEJM, Lancet |
| Flagship and sibling journal | Fig. 3H | Nature and Nat Commun; Cell and Cell Rep; Lancet and EClinicalMedicine; Science and Sci Adv; JAMA and JAMA Netw Open; Circulation and J Am Heart Assoc |
| Society and high-volume journal | Fig. 3I | J Immunol and Front Immunol; Cancer Res and Cancers (Basel); J Virol and Viruses; J Biol Chem and Int J Mol Sci; J Neurosci and Front Neurosci; J Physiol and Front Physiol; Endocrinology and Front Endocrinol; Circ Res and Front Cardiovasc Med |
| US and European society journals | Fig. 6, A and B; figs. S6 and S7 | Circulation and Eur Heart J; Circ Res and Cardiovasc Res; Arterioscler Thromb Vasc Biol and Atherosclerosis; J Clin Oncol and Ann Oncol; Gastroenterology and Gut; Hepatology and J Hepatol; Diabetes Care and Diabetologia; Am J Respir Crit Care Med and Eur Respir J; Arthritis Rheumatol and Ann Rheum Dis; Blood and Haematologica; Neurology and Eur J Neurol |
| US and European flagship society journals | Fig. 6, C and D | Circulation and Eur Heart J; J Urol and Eur Urol; Neurology and Eur J Neurol; J Clin Oncol and Ann Oncol; Arthritis Rheumatol and Ann Rheum Dis; Am J Respir Crit Care Med and Eur Respir J; Diabetes Care and Diabetologia; Hepatology and J Hepatol; Gastroenterology and Gut; Blood and Haematologica |
| US and European sister journals | Fig. 6, C and D | Ann Am Thorac Soc and ERJ Open Res; Clin Gastroenterol Hepatol and United European Gastroenterol J; Kidney360 and Clin Kidney J; Arthritis Care Res and RMD Open; Hepatol Commun and JHEP Rep; Blood Adv and HemaSphere; JCO Glob Oncol and ESMO Open |
| Annual reports and guideline series | Fig. 2H, fig. S4E | Cancer Statistics (CA Cancer J Clin); Heart Disease and Stroke Statistics (Circulation); Standards of Care in Diabetes (Diabetes Care); Alzheimer's Disease Facts and Figures (Alzheimers Dement); CBTRUS Statistical Report (Neuro Oncol); Database resources of the National Center for Biotechnology Information (Nucleic Acids Res); ESC Guidelines (Eur Heart J); ACC/AHA Guidelines (J Am Coll Cardiol) |
| Int J Surg reporting guidelines | Fig. 5 | SCARE, PROCESS and STROCSS (15 papers); comparison case report journal: J Surg Case Rep |
| Regions | Fig. 6E | North America: USA, Canada, Mexico. Europe: the countries of Europe, including Russia, Ukraine and the United Kingdom, but not Turkey. East Asia: China (with Hong Kong and Macau), Japan, South Korea, North Korea, Taiwan, Mongolia. South Asia: India, Pakistan, Bangladesh, Sri Lanka, Nepal, Bhutan, Maldives, Afghanistan. South America: the 12 countries of the continent. Oceania: Australia, New Zealand, Fiji, Papua New Guinea. Africa: the countries of Africa. Other countries are counted in totals but in none of these regions. Fig. 1 and fig. S1 use the regions named in those figures. |

Journal names follow PubMed's abbreviations. Pairs were chosen by hand, as described in materials and methods.

**Data S1. (separate file)** Data behind each figure panel. Microsoft Excel workbook with one sheet per panel or group of panels; the Contents sheet lists each sheet, the panels it supports and the number of rows.

## REFERENCES

1. Y. Xie, C. Zhang, Q. Lai, China’s rise as a major contributor to science and technology. Proc. Natl. Acad. Sci. U.S.A. 111, 9437-9442 (2014).

2. M. A. Hanson, P. G. Barreiro, P. Crosetto, D. Brockington, The strain on scientific publishing. *Quant*. Sci. Stud. 5, 823–843 (2024).

3. E. Garfield, Citation indexes for science: a new dimension in documentation through association of ideas. Science 122, 108–111 (1955).

4. E. Garfield, Citation analysis as a tool in journal evaluation. Science 178, 471–479 (1972).

5. E. Garfield, The history and meaning of the journal impact factor. JAMA 295, 90–93 (2006).

6. E. C. McKiernan, L. A. Schimanski, C. Muñoz Nieves, L. Matthias, M. T. Niles, J. P. Alperin, Use of the Journal Impact Factor in academic review, promotion, and tenure evaluations. eLife 8, e47338 (2019).

7. P. O. Seglen, Why the impact factor of journals should not be used for evaluating research. BMJ 314, 498–502 (1997).

8. B. Brembs, K. Button, M. Munafò, Deep impact: unintended consequences of journal rank. Front. Hum. Neurosci. 7, 291 (2013).

9. San Francisco Declaration on Research Assessment (2012); https://sfdora.org/read/.

10. D. Hicks, P. Wouters, L. Waltman, S. de Rijcke, I. Rafols, Bibliometrics: The Leiden Manifesto for research metrics. Nature 520, 429–431 (2015).

11. C. M. Ketcham, J. M. Crawford, The impact of review articles. Lab. Invest. 87, 1174–1185 (2007).

12. A. W. Wilhite, E. A. Fong, Coercive citation in academic publishing. Science 335, 542–543 (2012).

13. B. R. Martin, Editors’ JIF-boosting stratagems: Which are appropriate and which not? Res. Policy 45, 1-7 (2016).

14. M. Rossner, H. Van Epps, E. Hill, Show me the data. J. Cell Biol. 179, 1091–1092 (2007).

15. B. I. Hutchins, K. L. Baker, M. T. Davis, M. A. Diwersy, E. Haque, R. M. Harriman, T. A. Hoppe, S. A. Leicht, P. Meyer, G. M. Santangelo, The NIH Open Citation Collection: A public access, broad coverage resource. PLOS Biol. 17, e3000385 (2019).

16. J. E. Hirsch, An index to quantify an individual’s scientific research output. Proc. Natl. Acad. Sci. U.S.A. 102, 16569-16572 (2005).

17. D. Hanahan, R. A. Weinberg, Hallmarks of cancer: the next generation. Cell 144, 646–674 (2011).

18. D. Hanahan, R. A. Weinberg, The hallmarks of cancer. Cell 100, 57–70 (2000).

19. R. L. Siegel, A. N. Giaquinto, A. Jemal, Cancer statistics, 2024. CA Cancer J. Clin. 74, 12–49 (2024).

20. R. A. Agha, A. J. Fowler, A. Saeta, I. Barai, S. Rajmohan, D. P. Orgill; SCARE Group, The SCARE Statement: Consensus-based surgical case report guidelines. Int. J. Surg. 34, 180–186 (2016).

21. D. L. Wheeler, D. M. Church, S. Federhen, A. E. Lash, T. L. Madden, J. U. Pontius, G. D. Schuler, L. M. Schriml, E. Sequeira, T. A. Tatusova, L. Wagner, Database resources of the National Center for Biotechnology. Nucleic Acids Res. 31, 28–33 (2003).

22. F. C. Fang, R. G. Steen, A. Casadevall, Misconduct accounts for the majority of retracted scientific publications. Proc. Natl. Acad. Sci. U.S.A. 109, 17028-17033 (2012).

23. National Library of Medicine, MEDLINE/PubMed baseline and update files (2026); https://ftp.ncbi.nlm.nih.gov/pubmed/.

24. iCite, B. I. Hutchins, G. M. Santangelo, iCite database snapshots (NIH Open Citation Collection), The NIH Figshare Archive (2026); 10.35092/yhjc.c.4586573.

25. Center for Scientific Integrity, Retraction Watch Database, made openly available by Crossref (downloaded 31 October 2026); https://www.crossref.org/documentation/retrieve-metadata/retraction-watch/.

26. Y. Benjamini, Y. Hochberg, Controlling the false discovery rate: a practical and powerful approach to multiple testing. J. R. Stat. Soc. Series B Stat. Methodol. 57, 289–300 (1995).

27. C. R. Harris, K. J. Millman, S. J. van der Walt, R. Gommers, P. Virtanen, D. Cournapeau, E. Wieser, J. Taylor, S. Berg, N. J. Smith, R. Kern, M. Picus, S. Hoyer, M. H. van Kerkwijk, M. Brett, A. Haldane, J. F. del Río, M. Wiebe, P. Peterson, P. Gérard-Marchant, K. Sheppard, T. Reddy, W. Weckesser, H. Abbasi, C. Gohlke, T. E. Oliphant, Array programming with NumPy. Nature 585, 357–362 (2020).

28. P. Virtanen, R. Gommers, T. E. Oliphant, M. Haberland, T. Reddy, D. Cournapeau, E. Burovski, P. Peterson, W. Weckesser, J. Bright, S. J. van der Walt, M. Brett, J. Wilson, K. J. Millman, N. Mayorov, A. R. J. Nelson, E. Jones, R. Kern, E. Larson, C. J. Carey, İ. Polat, Y. Feng, E. W. Moore, J. VanderPlas, D. Laxalde, J. Perktold, R. Cimrman, I. Henriksen, E. A. Quintero, C. R. Harris, A. M. Archibald, A. H. Ribeiro, F. Pedregosa, P. van Mulbregt, SciPy 1.0 Contributors, SciPy 1.0: fundamental algorithms for scientific computing in Python. Nat. Methods 17, 261–272 (2020).

29. J. D. Hunter, Matplotlib: a 2D graphics environment. Comput. Sci. Eng. 9, 90–95 (2007).

30. D. J. Tyrrell, IMPACT: code for "Quantifying Biomedical Publishing and Citation Metrics", version 1.0.0, Zenodo (2026); 10.5281/zenodo.24095909.

